# Slide-wide association studies using whole-slide images and a label-free tile vocabulary

**DOI:** 10.64898/2026.12.01.770550

**Authors:** Steven Hart, Marwan Abbas, Thomas Tavolara

## Abstract

Whole-slide images reflect many traits, yet finding the tissue behind each trait still means training a model for it. We introduce the slide-wide association study (SlideWAS), which gives every tissue pattern a name and a calibrated p-value, as genetics does for variants. Each tile is coded once, with no labels, as a 3-byte string whose share of a patient’s tiles is tested against any trait with saddlepoint-estimated permutation p-values. Validity was established in The Cancer Genome Atlas breast cancer cohort, where 43 clinical and molecular variables gave 2,596 associations, with p-values accurate or conservative at the threshold. Associations kept their direction in unseen sites (92–98% in the 10 best-powered traits) and two independent cohorts (86%). Associated strings showed recognizable tissue and exposed site effects. Across 17,172 genes, 1,009 kept associations beyond proliferation and purity. Coded once, slide archives can be scanned for any trait, as genomes are.

## Introduction

A whole-slide image is a digital scan of a tissue section, so large that software reads it as thousands of small square tiles. Pathology foundation models turn each tile into an embedding, a list of several hundred numbers that describes the tile[1–5]. Linking slides to a trait, such as a tumor subtype, a mutation or the expression level of a gene, still means training a model for each trait. The standard approach is multiple-instance learning, which learns from one label for the whole slide[6, 7]. Mean pooling, its simplest form, fits a linear model to the average of a patient’s tile embeddings. Attention-based multiple-instance learning (ABMIL) learns a weight for each tile[6]. Each model returns one predictor for one trait, so a scan of the transcriptome needs about 20,000 models, one per protein-coding gene. Models such as HE2RNA and SEQUOIA predict all genes at once[8, 9], but their outputs are fixed when trained, so each new trait needs another model.

These methods return a predictor and a map of tile scores. Discovery asks a different question, which tissue patterns differ between groups of patients, and it needs a calibrated statistic for each pattern. A p-value is calibrated when it is as rare as it claims to be, so that 1 test in 20 falls below 0.05 when there is nothing to find. Such a statistic needs units that stay the same across traits and cohorts, and the tile scores of a model are units of that model alone. The statistic must also account for site, the hospital that collected and stained the tissue. In The Cancer Genome Atlas (TCGA), networks can tell the site from the tissue image even after stain normalization, and this signal biases predicted survival, mutations and tumor stage[10–12]. Foundation-model embeddings carry the same site bias[13].

Genetics had the same need, with the benefit of a fixed reference. Variants (discrete deviations from the reference) are read once for each person. Each is then tested against one trait in a genome-wide association study (GWAS), or against many in a phenome-wide association study (PheWAS)[14, 15]. The statistics are calibrated, findings are repeated in new cohorts, and a label such as an rsID names the same variant in every study. In digital pathology, tile embeddings are continuous, so a discrete reference has to be built. Histomorphological phenotype learning (HPL) built one from a few dozen clusters of tiles and correlated each patient’s cluster shares with outcomes and gene expression, with all sites pooled[16]. The usual tool, k-means clustering, fits one center for each pattern and compares each tile of *d* numbers with all *C* centers, at a cost of *O*(*Cd*). A product quantizer instead splits the embedding into *m* parts and clusters each part on its own[17, 18]. With 256 clusters per part it tells apart *C* = 256*^m^* patterns for *O*(*C*^1^*^/m^d*) per tile, the cost of a k-means with 256 centers, and it stores a tile in *m* bytes. Each added byte multiplies the patterns by 256 at little added cost, so the code can grow finer as an archive grows.

Here we describe the slide-wide association study (SlideWAS), which scans whole-slide images the way a PheWAS scans genomes. SlideWAS codes each tile once, with no human labels, into a string of a few bytes. It then describes each patient by the share of their tiles in each string. Every string is tested against any binary or continuous trait with a permutation test within site. As in biobank-scale genetics[19–21], the saddlepoint approximation estimates the p-value of that test without running the permutations, so a very small p-value costs as little to compute as a large one. We use it to scan breast cancer slides across the phenome and the transcriptome, test whether the findings hold in unseen sites and independent cohorts, and show the tiles behind each finding. Once a codebook is shared, a string names the same tissue pattern in every cohort, so it can be looked up, cited and tested again like a genetic variant.

## Results

### A label-free vocabulary of tile strings

We built the vocabulary on the breast cancer cohort of TCGA (TCGA-BRCA), 1,062 patients whose slides give 4,074,948 tiles. The CONCH v1.5 foundation model embedded each tile as 768 numbers, about 3 kilobytes. A product quantizer then cut the embedding into 3 parts and replaced each part with the index of the closest of 256 learned patterns, known as codewords (Fig. 1a). Each index takes 1 byte, and we write the 3 bytes as a 4-character string such as +voS, which labels the whole tile. The table of codewords, the codebook, was fitted once on all tiles, with no human label.

**Fig. 1.**
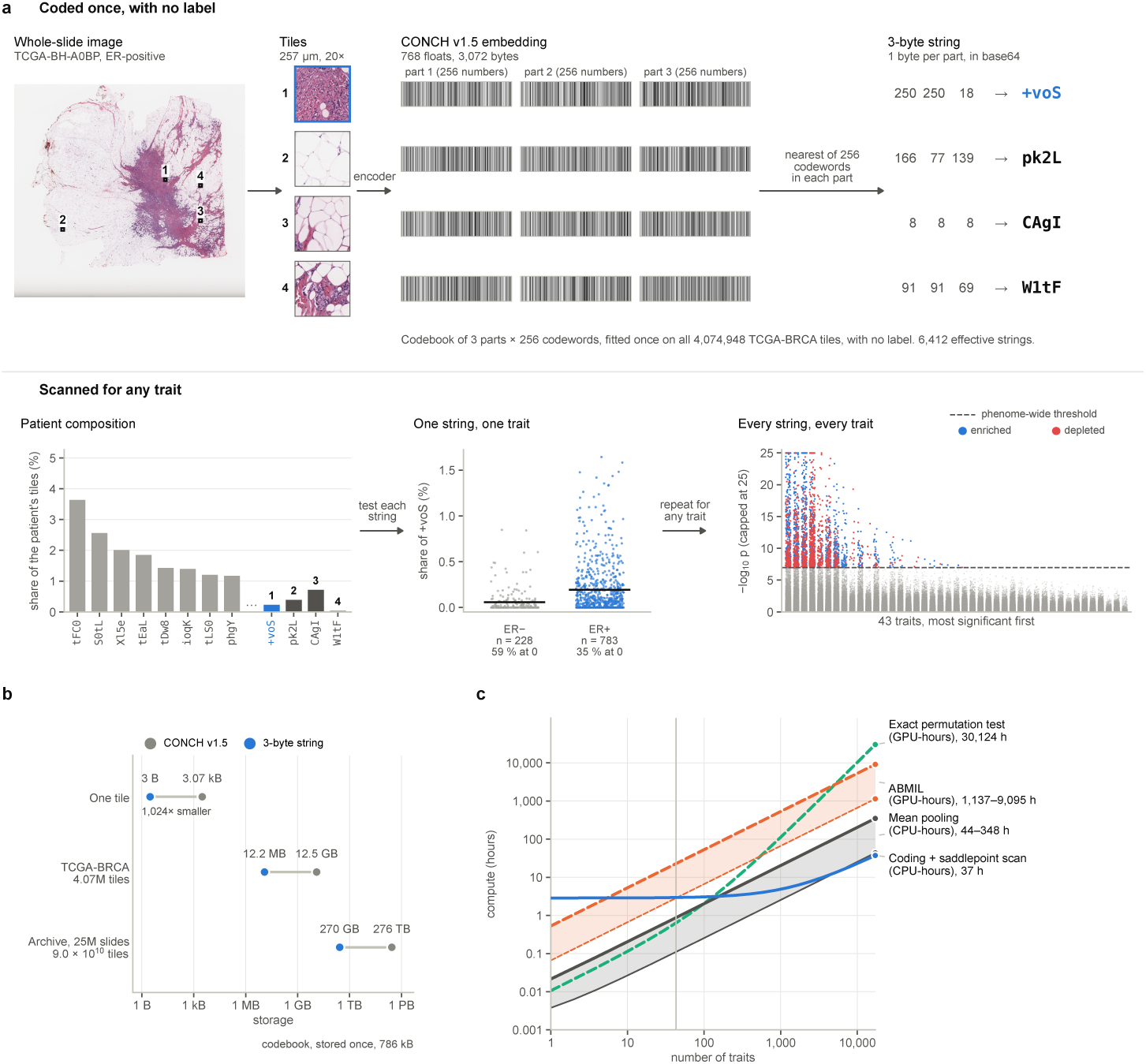
SlideWAS codes tiles once and scans any trait. **a**, One ER-positive TCGA-BRCA patient. Top, four tiles (512 px at 20*×*, 257 `µ`m wide) embedded with CONCH v1.5 as 768 numbers. The product quantizer replaces each of 3 parts of the embedding (gray scale) with the index of its nearest codeword, one byte each. The 3 bytes, written in base64, are the tile’s string. Bottom left, the patient’s composition, the share of their tiles in each string. Bottom middle, the share of string +voS (tile 1) in each of the 1,011 patients with ER status (bars, means). Bottom right, *−* log_10_ *p* (capped at 25) of every tested string in each of the 43 traits, ordered by smallest p. Colored points are phenome-wide associations, enriched (blue) or depleted (red). Dashed line, Bonferroni 5% over 474,643 tests (1.05 *×* 10*^−^*^7^). The example was chosen by a fixed rule (Methods). **b**, Storage of an embedding and of a 3-byte string for one tile, for TCGA-BRCA, and for 25 million slides at TCGA-BRCA’s mean of 3,597 tiles per slide. **c**, Compute against the number of traits (Methods). Saddlepoint scan, 7.2 CPU-seconds per trait on one core, after coding all tiles once (at most 2.9 CPU-hours). Exact permutation test, the fewest permutations at which an association can reach the phenome-wide threshold. ABMIL and mean pooling, bands from one fit per fold (lower edge) to the 40-fit training recipe (upper edge, 0.53 GPU-hours and 73 CPU-seconds per trait). Vertical line, 43 traits. CPU-hours and GPU-hours measure different resources.

The tiles fell into 113,650 distinct strings. A patient with at least one tile of a string is a carrier of it, and the 13,286 strings with at least 20 carriers held 89.5% of all tiles. Three bytes is the finest code for which at least 80% of a patient’s tiles had a string with 20 or more carriers (Extended Data Fig. 1).

A patient is then described by a composition, the share of their tiles in each string (Fig. 1a). Shares sum to 1, so every patient counts equally, whatever their tile count. To test a string against a binary trait, we add up its shares over the patients who have the trait. This share sum is compared with the values it takes when the trait is shuffled among patients of the same site, since sites differ in staining and in patient mix. For a continuous trait, each share is weighted by how far the patient’s value lies from the site average, and a second statistic built on ranks must agree (Methods).

For example, string +voS was enriched in patients with estrogen receptor (ER)-positive tumors. Its share sum lay 6.6 standard deviations above the shuffled average (*z* = 6.6, *p* = 6 *×* 10*^−^*^19^). It was carried by 65% of these patients and 41% of ER-negative patients (Fig. 1a).

Strings are cheap to store and to scan (Fig. 1b,c). The 12.5 GB of TCGA-BRCA embeddings became 12.2 MB of strings. Coding is paid once, and one trait then took a median of 7.2 CPU-seconds, about the cost of the leanest model trained for each trait (Methods). The gain is in what the scan returns, a calibrated p-value for every string in place of one predictor per trait.

### Calibrated p-values for sparse tile shares

A scan runs many tests, so each must pass a strict threshold. We used the Bonferroni threshold, 0.05 divided by the number of tests, which holds the chance of any false finding at 5%. A string that passes it is associated with the trait, and the association is enriched when the string rises with the trait and depleted when it falls. A p-value from shuffling can be no smaller than 2 divided by the number of shuffles. At the scale of a transcriptome, an association would need at least 7.6*×*10^9^ shuffles per trait, about 30,000 GPU-hours in all (Fig. 1c). SlideWAS therefore estimates the p-value with the saddlepoint approximation, which computes the tail of the shuffled distribution from the shares and the trait.

The saddlepoint approximation is needed because tile shares are far from a bell curve (Fig. 2a). The median string was carried by 4.1% of patients, so the other 96% had a share of 0, and a few carriers had very large shares. We tested calibration with null scans, in which the trait is shuffled within site so that every association is false. A calibrated method finds a false association in about 5% of such scans. The normal approximation found one in 46% of binary scans, and its p-values below 10*^−^*^6^ were 285 times as common as expected (Fig. 2b,c). The saddlepoint found one in 6.0% of binary scans and in 0.25% of continuous scans. Testing within site matters as much as the tail. On 30 clusters built as in HPL, its test over pooled sites found a false association in 30% of binary and 68% of continuous null scans, against 4.0% and 1.3% for SlideWAS on the same clusters (Supplementary Note 5).

**Fig. 2.**
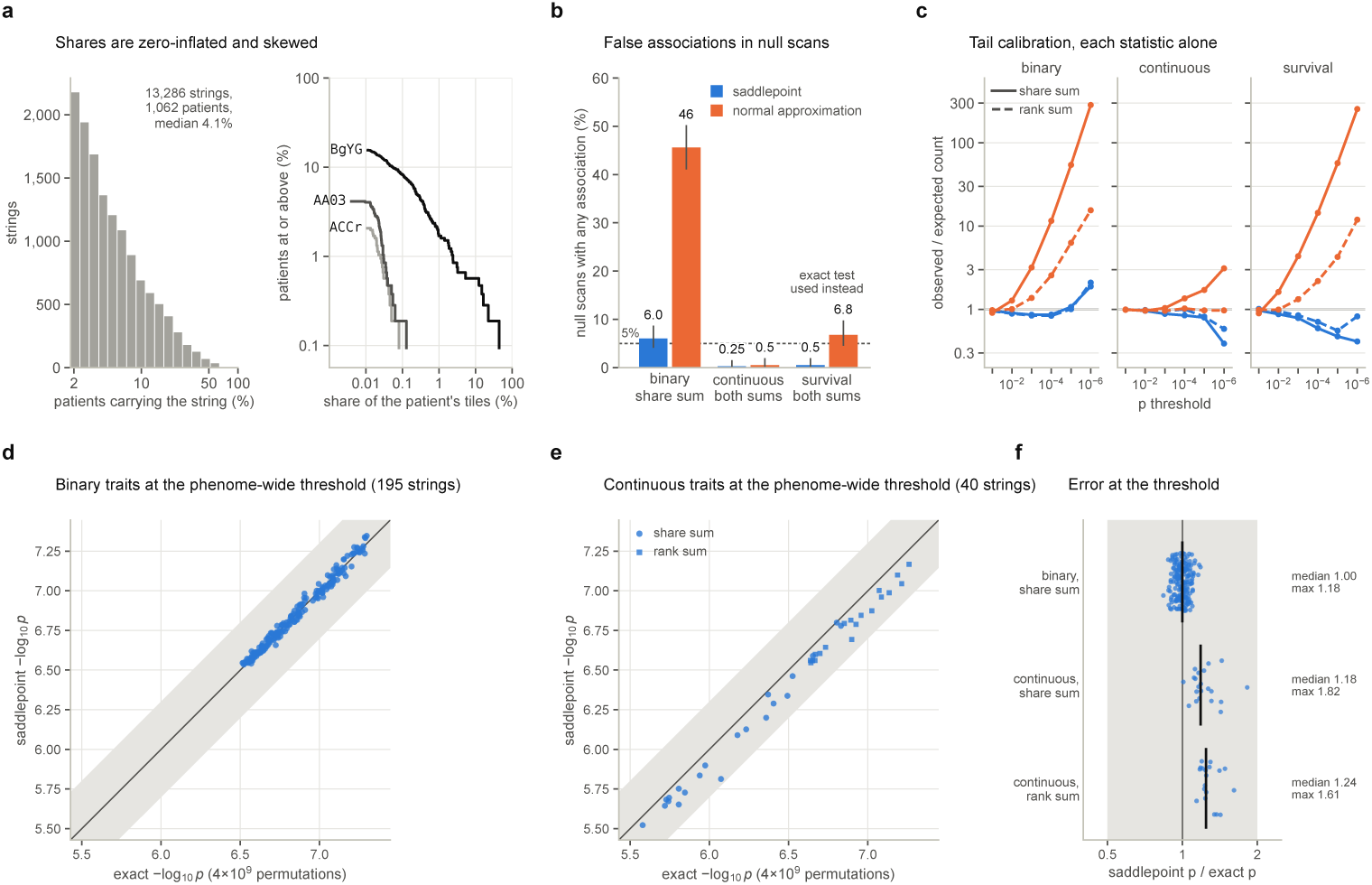
The saddlepoint null is calibrated for zero-inflated shares. **a**, Left, the 13,286 strings carried by at least 20 of the 1,062 TCGA-BRCA patients, by the share of patients who carry them (median 4.1%). All other patients have a share of 0. Right, the share of patients at or above each share of their tiles, for strings at the 10th, 50th and 90th percentiles of carriers (22, 44 and 165 patients). **b**, Null scans (trait permuted within site) that find any association at Bonferroni 5% within the trait, for the saddlepoint and the normal approximation, each kind of trait under its significance rule (Methods). Survival traits are tested by the exact test, and their saddlepoint is shown under the two-sum rule. There were 480 binary, 400 continuous and 400 survival scans. Lines, 95% Wilson intervals. Dashed line, 5%. **c**, Observed over expected count of null p-values below each threshold, for each statistic alone. Colors as in **b**. **d**, Binary traits. Saddlepoint against exact permutation *−* log_10_ *p* of the share sum (4 *×* 10^9^ within-site permutations) for the 195 measurable strings within a factor of 3 of the phenome-wide threshold (Methods). Line, equality. Gray band, within a factor of 2. **e**, Continuous traits, as in **d**, for 21 share-sum strings within a factor of 30 of the threshold and 19 rank-sum strings within a factor of 3. **f**, Saddlepoint p over exact p for the strings of **d** and **e**. Bar, median. Gray band, within a factor of 2.

We then compared the saddlepoint p-value with the exact answer from 4 *×* 10^9^ shuffles, for strings near the threshold of the 43-trait scan. For binary traits, the 195 strings checked had a median error of 4.5%, and the largest error was a factor of 1.2 (Fig. 2d,f). For continuous traits, the saddlepoint p-value was at or above the exact one for all 40 strings checked, by a median factor of 1.18–1.24 and at most 1.8 (Fig. 2e,f). A p-value that is too large can only cause an association to be missed.

### A phenome-wide scan of breast cancer slides

We scanned 43 clinical and molecular variables on the same strings (Fig. 3a and Extended Data Table 1). As in a PheWAS, we refer to each as a trait, though some record treatment or the year of diagnosis. Eleven are established prediction tasks, among them histologic type, receptor status, PAM50 molecular subtype and three gene mutations. The other 32 are every clinical field of TCGA with enough patients to test. The side of the affected breast, left or right, serves as a negative control. The Bonferroni threshold over all 474,643 tests was 1.05 *×* 10*^−^*^7^.

**Fig. 3.**
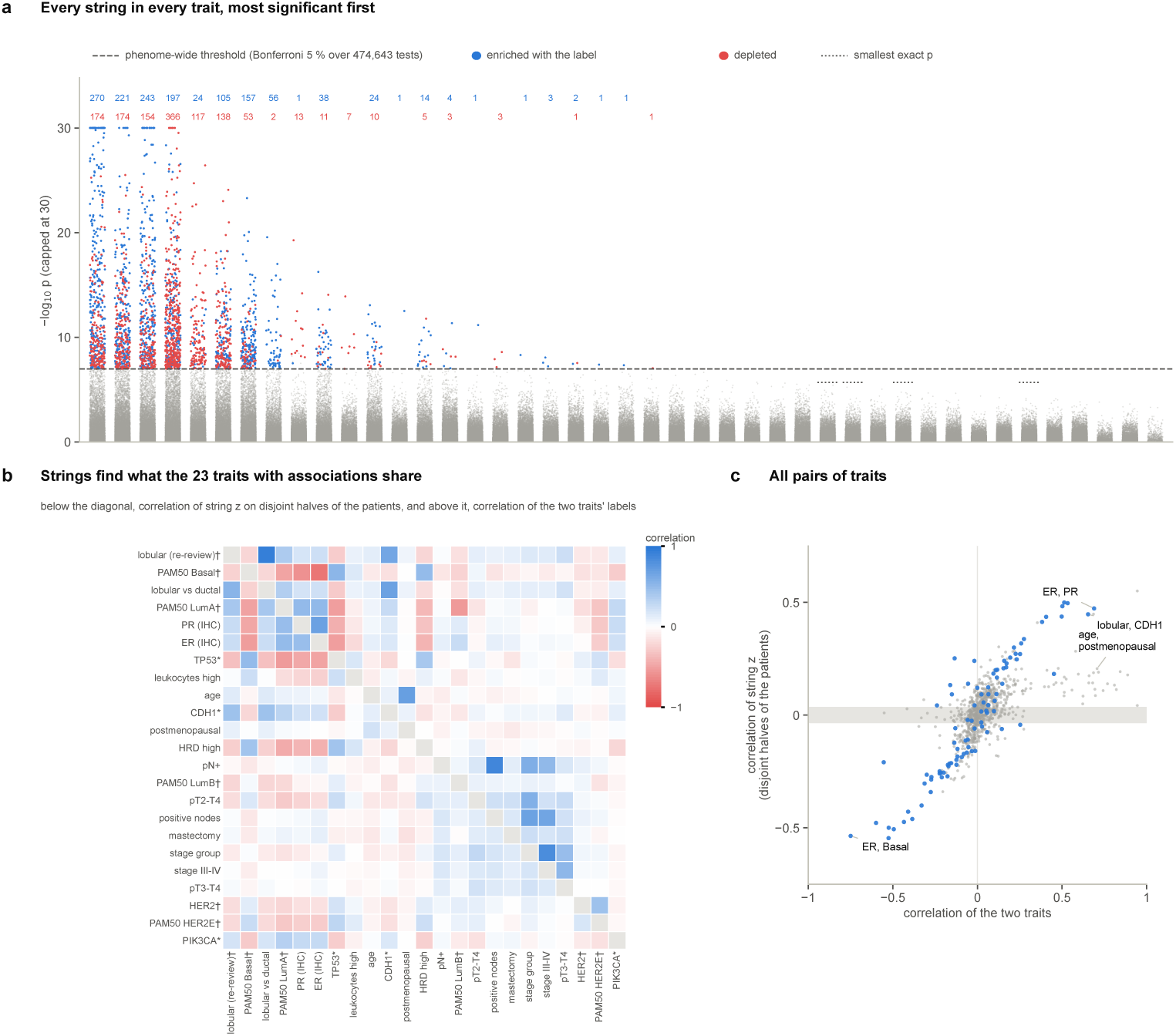
A phenome-wide scan of TCGA-BRCA, and the string profiles that related traits share. **a**, Every 3-byte string in each of 43 traits (474,643 tests), traits ordered from the most significant to the least. Dashed line, Bonferroni 5% over all tests (1.05 *×* 10*^−^*^7^). Blue, enriched phenome-wide (more common in cases, with larger values or with events). Red, depleted. Numbers above each trait, enriched over depleted associations. Dotted lines, the smallest p the exact test can reach (survival traits, 10^6^ draws). *, somatic mutation (MC3). *^†^*, label from Thennavan et al.[22]. **b**, Correlation among the 23 traits with a phenome-wide association, in the order of **a**. Below the diagonal, the correlation of string *z* between two traits scanned on disjoint halves of the patients (Spearman over strings tested in both, mean of 20 random splits). Above the diagonal, the correlation of the two traits’ labels over patients labeled for both. Blue, positive. Red, negative. **c**, The correlation of string *z* on disjoint halves against the correlation of the two traits. Gray, all 902 pairs of the 43 traits (Spearman 0.67). Blue, the 91 pairs of the 14 runs of the 11 prediction tasks (0.90). Gray band, the range of the same correlation with the labels permuted within site, all traits together. Disjoint halves remove the correlation that shared patients produce when there is no signal (Methods).

The scan found 2,596 associations in 23 traits, on 1,122 distinct strings. Clumped by co-occurrence, as correlated variants are in genetics, they formed 638 independent signals (Methods). The luminal A subtype had the most (563). Every prediction task had at least one association. The negative control had 0 associations and a genomic inflation factor of 1.04, where 1 means that small p-values are as rare as chance predicts. The four survival end points (78–145 events each) also had none.

One vocabulary also lets traits be compared over all strings, including those below the threshold, much as genetic correlation compares traits over all variants[23]. We scanned the two traits of a pair on disjoint halves of the patients, because two scans of the same patients agree whenever their labels are correlated (Methods). The more two traits were correlated, the more their *z* scores agreed across strings (Spearman 0.67 over all 902 pairs, Fig. 3b,c). ER status and the basal-like subtype, which is mostly ER-negative[24], had opposite profiles (*−*0.54). With shuffled labels the agreement stayed below 0.04.

A separate scan of 239 mutated genes was selective, with associations in TP53 and CDH1 alone (Supplementary Note 1 and Supplementary Fig. 1).

### Associations replicate in unseen sites and new cohorts

A finding should hold in new patients, so we first held out whole sites. The sites were split into 5 folds. Associations found on 3 folds were tested in a held-out fold. By chance, half of them would keep their direction. In each of the 10 traits with more than 100 associations, 92–98% kept it (binomial *p <* 10*^−^*^33^ each, Fig. 4a). In these traits 51–79% of associations also reached one-sided *p <* 0.05 in the held-out fold, where chance gives 5%.

**Fig. 4.**
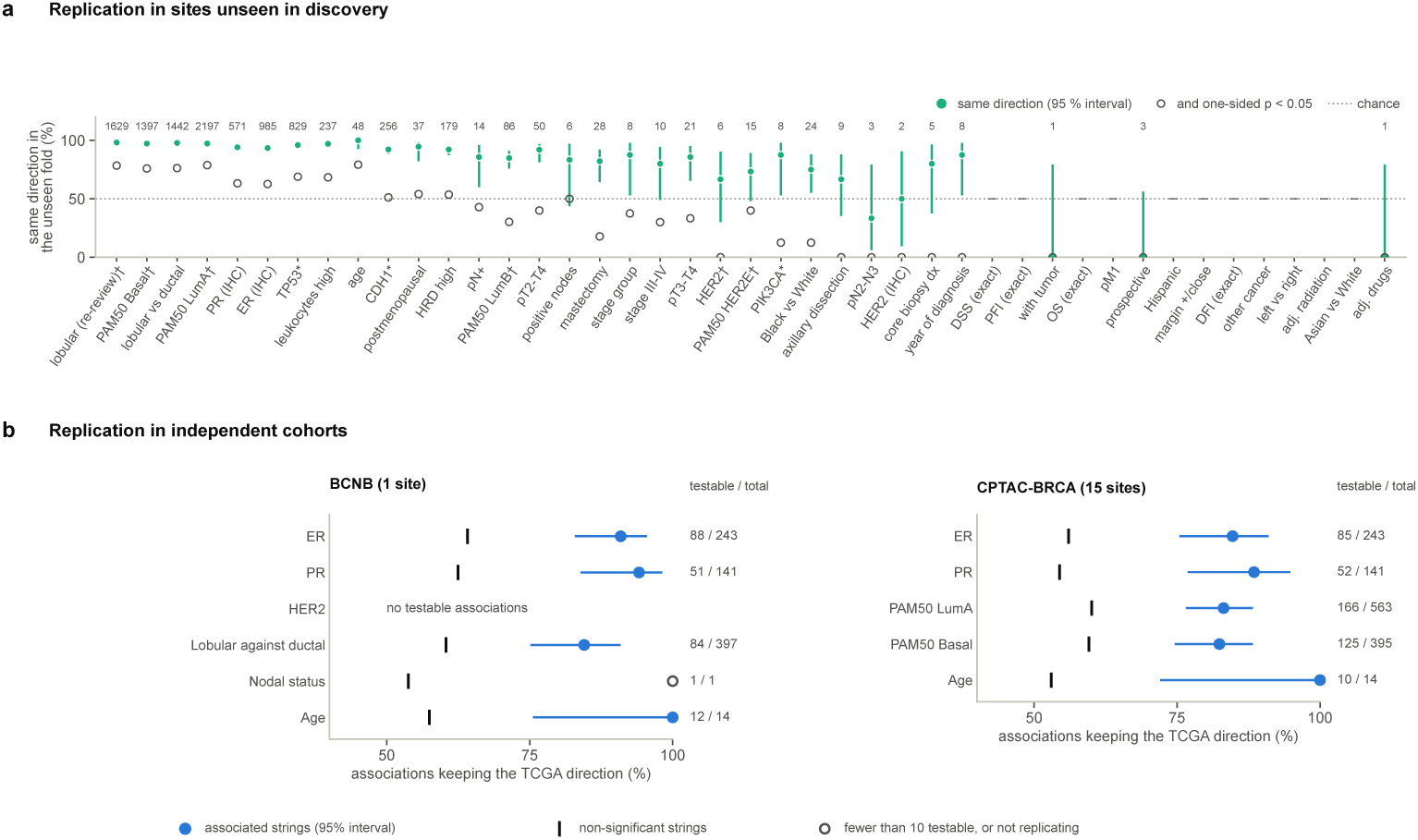
Associations replicate in unseen sites and in independent cohorts. **a**, Replication in unseen sites. Associations found on 3 training folds (Bonferroni 5% within the trait, under each trait’s significance rule) are checked in the held-out fold, whose sites gave discovery no label, and pooled over the 5 folds. Traits are in the order of Fig. 3a. Dots, share of associations that keep their direction, with 95% intervals. Rings, the share that also reach one-sided *p <* 0.05. Dotted line, chance for direction. Numbers above, associations checked, with a dash for a trait with none. *, somatic mutation (MC3). *^†^*, label from Thennavan et al.[22]. **b**, The TCGA-BRCA codebook, fitted once with no label, and the phenome-wide TCGA associations are frozen and applied to the tiles of two external cohorts (Extended Data Table 3). Each association is tested by the share sum, one-sided in the TCGA direction, by exact permutation within site. An association is testable if at least 5 external patients carry its string. Dots, the share of testable associations that keep the TCGA direction, with its 95% interval when at least 10 are testable. Bars, the same share for the non-significant strings TCGA tested for the trait. Filled dots, pairs that replicate (one-sided binomial test against that baseline, Bonferroni over the 9 pairs with at least 10 testable associations). Right, testable and total associations.

We then froze the codebook and the TCGA associations and applied both to BCNB, with core-needle biopsies of 1,055 patients from one site, and CPTAC-BRCA, with 118 patients from 15 sites (Fig. 4b and Extended Data Tables 2 and 3). Eleven pairs of trait and cohort had a matching TCGA trait. Of their 2,152 associated strings, 674 had at least 5 external carriers and could be tested, and 581 of these (86%) kept the TCGA direction. Per pair the share was 82–100%, against 53–64% for non-significant strings. All 9 pairs with at least 10 testable associations replicated, and 42% of these associations reached one-sided *p <* 0.05 in the new cohort. Stronger associations were testable more often (19% in the weakest quarter of *|z|*, 44% in the strongest). Direction was kept most often by common strings that were stable under rotation (Methods).

### Strings keep the label signal of the embeddings

To check that coding keeps the label signal, the effects of the associated strings were summed into a prediction, weighted by the patient’s shares (Methods). We measured accuracy by the area under the receiver operating characteristic curve (AUROC), which is 0.5 for a random guess and 1 for a perfect one, on patients from unseen sites. Across the 11 tasks, SlideWAS was within 0.045 of mean pooling on the full embeddings, and ahead of it for lobular histology (0.961 against 0.922, Extended Data Table 4). ABMIL, which learns how to pool tiles for each task, was higher by about 0.03 on typical tasks and by 0.087 on HER2.

Prediction also tests the vocabulary itself. Strings built on four other foundation models gave fewer associations and lower accuracy than those built on CONCH v1.5 (Extended Data Table 5). A codebook fitted on five other studies kept 10 of the 11 tasks inside the 95% interval of the TCGA codebook (Extended Data Fig. 2 and Supplementary Note 2). A quarter turn changed the string of 66% of tiles, yet strings built on embeddings averaged over all 8 orientations predicted as well as the original strings (Extended Data Fig. 3 and Supplementary Note 3). Clusters from k-means on the whole embedding came close to the strings with 16,384 centers, lost power with 65,536 and took 48 to 217 times longer to code on a CPU (Supplementary Note 4). The 30 HPL clusters gave 129 associations against 2,596, and accuracy fell on 20 of the 43 traits (Supplementary Note 5).

### Associated strings show tissue that readers can inspect

Every association comes with tiles that a reader can look at. For ER status, the strings that rose with ER positivity showed fat and sparse, collagen-rich stroma. Those that fell showed dense cellular tumor, lymphocytes, necrosis and hemorrhage (Fig. 5a). This is consistent with the higher grade and denser immune infiltrate of ER-negative tumors[25, 26]. For age, strings showing terminal duct lobular units, small ducts and acini in loose stroma fell with age, and a string showing dense hyalinized collagen rose (Fig. 5b). This is consistent with the involution of breast lobules with age[27]. The codebook was fitted with no knowledge of either trait.

**Fig. 5.**
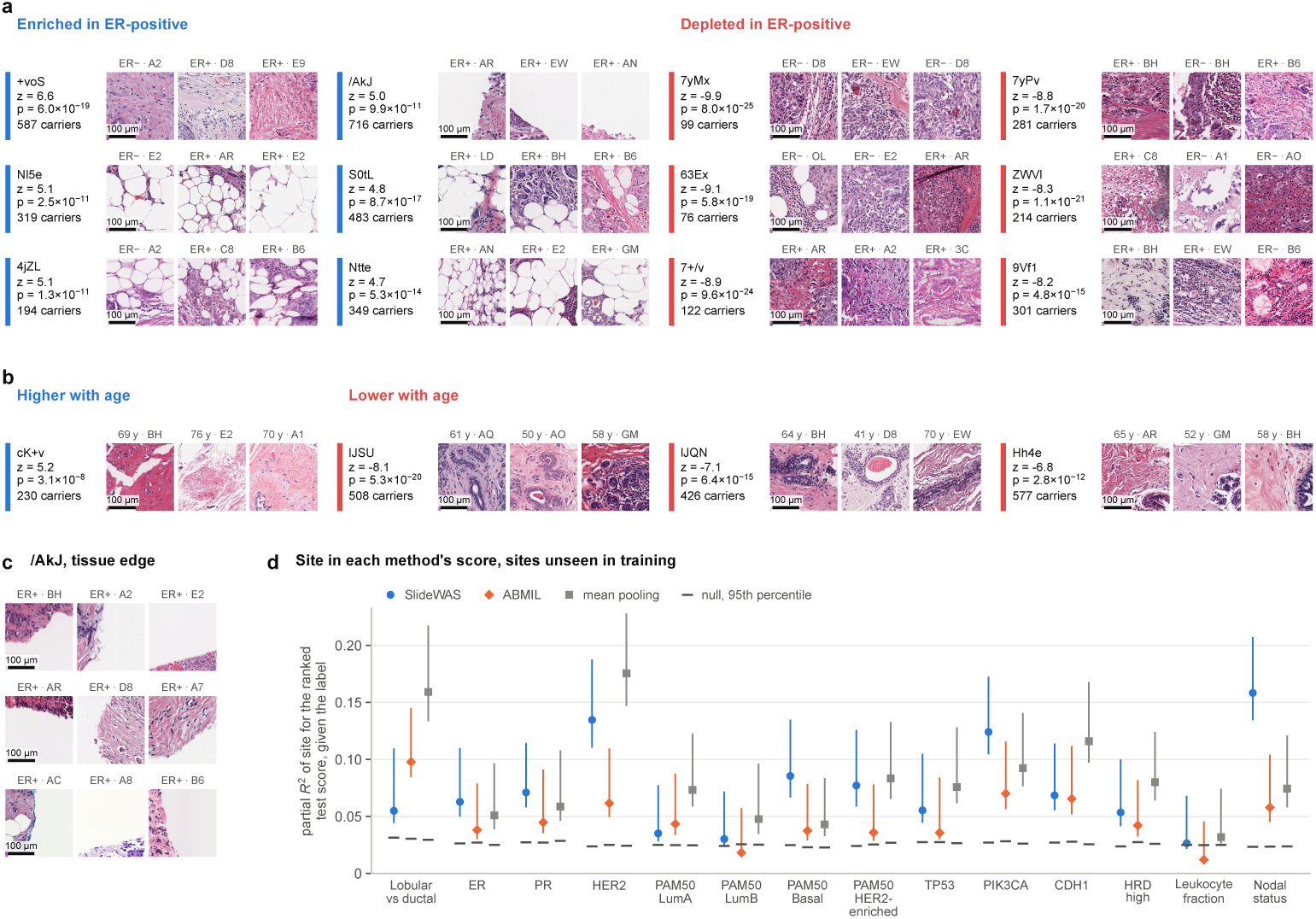
Associated strings show recognizable tissue and make site effects inspectable. **a**, The 6 phenome-wide ER associations with the largest *|z|* in each direction. *z* and p refer to the share sum with its saddlepoint p (the scan of Fig. 1). For each string, 3 ER-labeled carriers were drawn at random, and one random tile of each is shown (512 px at 20*×*, scale bar 100 `µ`m). Above each tile, the patient’s ER status and tissue source site. **b**, The same for age, showing the phenome-wide associations (share and rank sums both passing, with one sign) with the largest share-sum *|z|*, up to 3 in each direction. One string rises with age. Above each tile, age at diagnosis and site. **c**, /AkJ, a string with a phenome-wide ER association that marks site in all 5 folds. One tile is shown from each of the 9 sites with the most ER-labeled carriers, with one carrier per site drawn at random. **d**, Partial *R*^2^ of site for the ranked test score, given the label, in test folds whose sites the model never saw, for SlideWAS, ABMIL and mean pooling. Lines, 95% patient-bootstrap intervals. Dashes, the 95th percentile of each method’s null, with site permuted within label and fold.

A string can also mark an artifact. String /AkJ, associated with ER, showed the edge of the tissue against bare glass, and its share varied by site in all 5 folds (Fig. 5c). On unseen sites, the prediction scores of every method carried information about site beyond the label (Fig. 5d). SlideWAS makes the effect visible, because the strings that vary by site can be listed, viewed and removed from a score. They made up 57–73% of the strings a score used, and removing them changed AUROC by *−*0.030 to +0.039 (Extended Data Fig. 4).

### A transcriptome-wide scan on the same strings

We then used the same strings at a scale 400 times larger. Each gene in the TCGA RNA sequencing data[28] became a binary trait, the third of patients with the highest expression against the third with the lowest. The 17,172 testable genes gave 158,187,097 tests in 1,047 patients and a Bonferroni threshold of 3.2 *×* 10*^−^*^10^.

The scan took 25 CPU-hours. It found 118,949 associations in 6,273 genes, on 1,177 strings (Fig. 6a). Most top genes act in the cell cycle (Fig. 6b), and much of the breast cancer transcriptome follows proliferation[29] and purity[30]. With each label adjusted within site for a proliferation index[31], tumor purity[32] and leukocyte fraction, 3,202 associations remained, in 1,009 genes. The 291 genes that track proliferation closely fell from 26,367 associations to 28. The 10 strongest genes left (Fig. 6c) include CDH1 (lobular growth) and PLIN1 (fat), so the strings carry signal beyond proliferation and tumor content. CDH1 ranked 1,354th before adjustment.

**Fig. 6.**
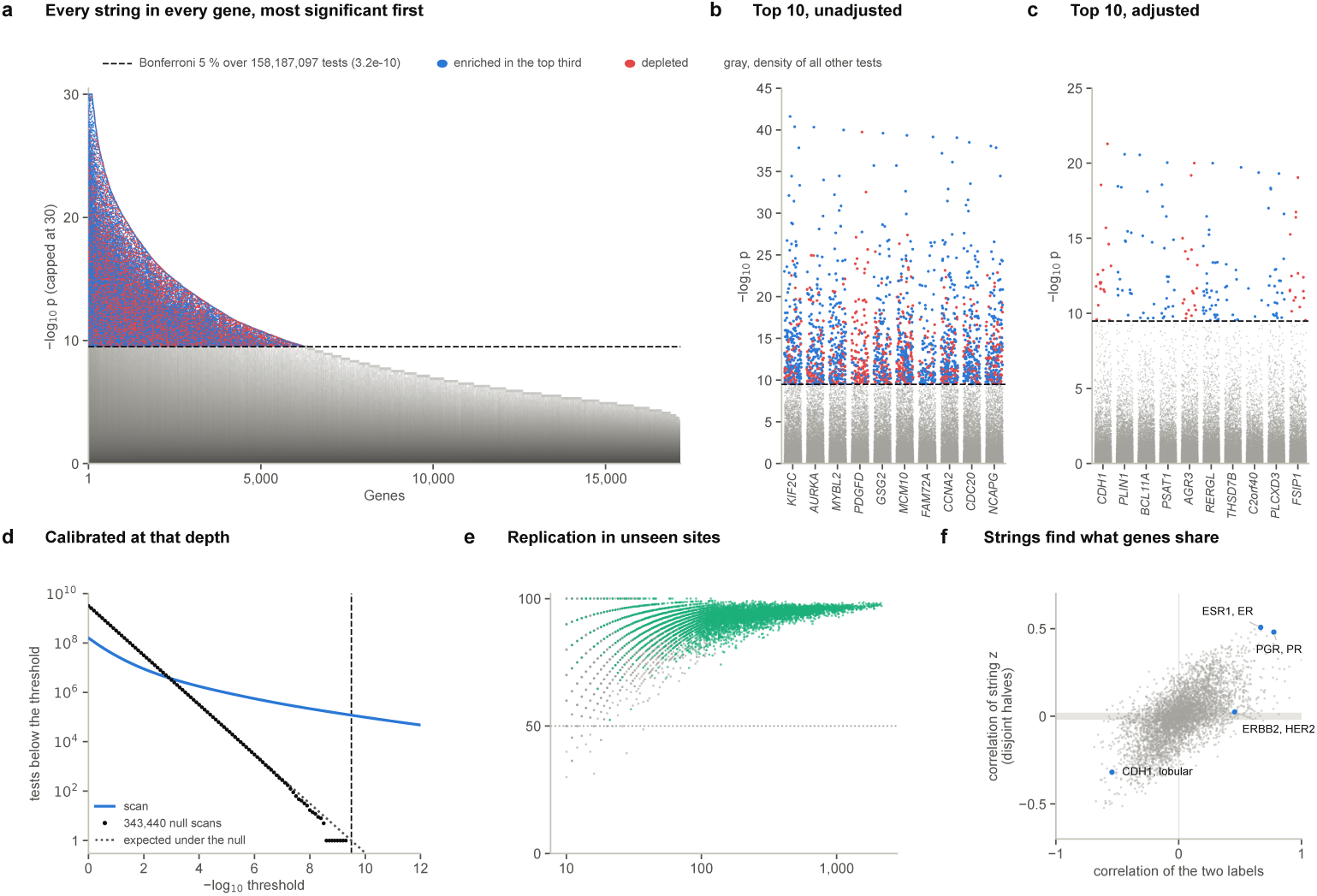
A transcriptome-wide scan of TCGA-BRCA. **a**, Every 3-byte string in each of 17,172 genes (top third against bottom third of the gene’s expression), genes ordered from the most significant to the least. Dashed line, Bonferroni 5% over the 158,187,097 tests (3.2 *×* 10*^−^*^10^). Blue, enriched in the top third. Red, depleted. Gray, density of the other tests. **b**, The 10 strongest genes of **a**, every string of a gene in one column. Colors as in **a**. **c**, The 10 strongest genes with each label adjusted within site for proliferation, tumor purity and leukocyte fraction. Dashed line, Bonferroni 5% over the 153,677,180 tests. The y-axes of **b** and **c** differ. **d**, Tests at or below each threshold in the scan and in 20 null scans of every gene (labels permuted within site), against the number expected under a uniform null. Dashed line, the threshold of **a**. **e**, Replication in unseen sites. For each gene, the share of its associations on 3 training folds (Bonferroni 5% within the gene) that keep their direction in the held-out fold, against the number checked. Green, genes with an association at the threshold of **a**. Gray, other genes. **f**, Correlation of string *z* between two genes on disjoint halves of the patients (one gene in each half, 20 splits) against the correlation of their labels, for 5,000 random pairs of genes (gray) and for genes against the clinical trait they encode (blue). Gray band, the range with labels permuted within site.

The checks held at this scale. Twenty null scans of every gene, 3.2 billion tests in all, found 0 associations where 1 was expected (Fig. 6d). For 19 strings near the threshold, the saddlepoint p-value was 0.75 to 1.25 times the exact one from 10^11^ shuffles, with a median of 1.00. Associations found on training folds kept their direction in held-out sites in 93.5% of 1,769,042 checks (Fig. 6e). On disjoint halves of the patients, genes with correlated expression had matching string profiles (Spearman 0.64 over 5,000 random pairs, Fig. 6f). A gene also matched the clinical trait it encodes (0.51 for ESR1 and ER status).

## Discussion

SlideWAS turns the analysis of slides into counting over a fixed vocabulary. Each tissue pattern receives a name and a calibrated p-value, so findings can be inspected tile by tile, compared across traits and tested again in new cohorts.

The vocabulary reflects the cohort and the encoder it was built on, and tile orientation spreads one tissue pattern over several strings. The codebook had seen every TCGA tile, so the external cohorts are the test of a frozen codebook.

The associations follow known breast cancer biology. ER-negative status, the basal-like subtype, TP53 mutation and high homologous recombination deficiency rose and fell with the same strings (Fig. 3b), which showed the dense tumor, necrosis and lymphocytes typical of basal-like tumors (Fig. 5a)[33]. Lobular histology shared its strings with CDH1 mutation, and the loss of E-cadherin it causes explains the scattered growth of lobular tumor cells[34]. Most gene associations followed proliferation and tissue content (Fig. 6b,c), so an association links a trait to tissue composition and leaves the cause open.

A string that varies by site may reflect slide preparation or the mix of patients a site sees, so such strings are flagged and kept. Batch correction of the embeddings, such as ComBat[35], is an alternative that requires a refitted vocabulary.

The scan complements a model trained for one trait, and ABMIL remained the more accurate predictor. The test for a string is deterministic, while the ranking of tiles within a slide varied between training folds, more for SlideWAS than for ABMIL attention (Supplementary Fig. 2). Survival traits currently rely on direct shuffling, and the p-values of continuous traits are slightly too large, so some associations may be missed.

A slide archive coded once becomes a vocabulary against which any trait can be tested. A reference codebook could extend this from one archive to the field. Fitted once on a broad range of sites, scanners and organs and then frozen, it would give every study the same coordinates, as a reference genome does. Such a reference would be versioned by encoder, like genome builds.

## Methods

### Cohorts and traits

The cohorts are listed in Extended Data Table 3. The discovery cohort is TCGA-BRCA[36], with 1,062 patients and 4,074,948 tiles. Each tissue source site, the hospital or center that collected the sample, was placed in one of five folds with PreservedSiteCV, balanced on ER status. A site is therefore never split between training and test data, as recommended for datasets with site bias[10]. For outer fold *k*, fold *k* + 1 is the inner-validation fold and the other three are training folds.

The 11 prediction tasks are lobular against ductal histotype, estrogen receptor (ER), progesterone receptor (PR) and HER2 status, PAM50 subtype[31] (4 classes, each against the rest), TP53, PIK3CA and CDH1 mutation, high homologous recombination deficiency (HRD)[37], leukocyte fraction[38] and nodal status. Each task has 824–1,045 patients. With PAM50 scanned as one class against the rest, the tasks give 14 runs. The clinical fields come from the TCGA clinical table and TCGA-CDR[39]. For a binary trait, cases are the patients with the trait, such as an ER-positive tumor or a TP53 mutation, and controls are the patients without it. A field is scanned if it has at least 20 cases and 20 controls (binary fields), 200 patients (continuous fields) or 20 events (survival fields). This holds for 32 of 36 fields, 24 binary, 4 continuous and 4 survival. ER, PR and nodal status are both tasks and clinical fields, with the same label on every patient, so each is counted once. This leaves 43 traits.

Two traits have labels from two sources. For the prediction tasks, lobular against ductal histotype, HER2 status and the four PAM50 classes are taken from Data S1 of Thennavan et al.[22], whose histology is a pathology re-review of the TCGA-BRCA slides. These labels are marked *^†^* in Fig. 3 and Extended Data Table 1. The clinical table has its own histological type and HER2 immunohistochemistry (IHC) fields, which are scanned as the separate traits lobular vs ductal and HER2 (IHC). The two sources cover different patients (796 against 910 for lobular), so they are kept apart.

The external cohorts are BCNB[40] (1,055 patients, core-needle biopsies) and CPTAC-BRCA[41] (118 patients with an ER label, with the site read from the case-ID prefix). HEROHE, CAMELYON16 and CAMELYON17[42–44] supply tiles for the codebook fitted on other studies.

### Tiles and embeddings

Tiles are 512 px at 20*×* magnification. They were read with the Trident patcher[45, 46] and embedded with CONCH v1.5 (768 dimensions)[2, 47]. The embeddings of four other encoders (GigaPath[4], Virchow2[5], UNI v2[48] and CTransPath[49]) were mapped onto the CONCH tiles. Each CONCH tile received the mean of the other encoder’s tiles whose center lies inside it, on average 3.9–5.1 tiles, or 1 tile for CTransPath at 10*×*.

### Tile strings

The product quantizer of FAISS 1.16[17, 18] was fitted with *m* = 3 parts, 8 bits per part and 25 iterations, on all TCGA tiles with no label. Each part holds 256 of the 768 numbers of the embedding. Its 256 codewords are the centers of a k-means fit on that part alone, and the part of a tile takes the index of its nearest codeword. A tile’s string is its whole code. The 3 indices make 24 bits, which are written as 4 base64 characters of 6 bits each. The effective number of strings is the exponential of the Shannon entropy of the tile counts. It equals the number of equally common strings that would have the same entropy, and it is 6,412 for the 3-byte code. The coverage of a patient is the share of their tiles whose string has at least 20 labeled carriers in the training folds of their fold. It is averaged over patients. The code length is the finest code with a coverage of at least 0.80, which is 3 bytes (coverage 0.809). A string can be tested only if at least 20 patients carry it, so coverage is the share of a patient’s tissue that the scan can test. Longer codes tell more patterns apart but spread the tiles over rarer strings, so coverage falls as the code grows finer, from 0.96 at 1 byte to 0.81 at 3 bytes and 0.61 at 4 (Extended Data Fig. 1a). The floor of 0.80 is a design choice that keeps four in five of a patient’s tiles in a testable string.

Three checks support this length (Extended Data Fig. 1). First, four other encoders agreed more with finer codes, by about 0.01 per doubling of effective strings, and agreement kept rising up to 3 bytes. Second, the gain held with stain removed. To remove stain, each tile’s color histogram (8 bins for each of red, green and blue, read at about 4 times downsampling) was computed on a sample of 1 million tiles. The other encoder’s embedding was fitted on the histogram by least squares, and the fit was subtracted, which removes the part of the embedding that color predicts linearly. With this color component removed, agreement was lower and rose more from the coarsest code to 3 bytes (GigaPath +0.11 against +0.08, Virchow2 +0.13 against +0.10). Third, codebooks refitted for each fold on the other folds alone gave the same picture, with a coverage of 0.802 and agreement about 0.01 lower for every code.

### Patient compositions and association statistics

A patient’s share of a string is the number of their tiles in that string divided by the number of all their tiles. A trait is tested on its labeled patients in the sites that can inform it. These are sites with both classes (binary traits), with at least 2 labeled patients (continuous traits), or with at least 2 labeled patients and 1 event (survival traits). The tested patients are the *n* of Extended Data Table 1 (987 for ER). The prediction tasks score every labeled patient (1,011 for ER, Extended Data Table 4). A string is tested if at least 20 of the tested patients carry it.

The trait enters the test as a residual *r* given site, which sums to 0 within each site. For a binary trait it is the label minus the site’s case fraction. For a continuous trait it is the Blom[50] inverse normal transform minus its site mean. For a survival trait it is the martingale residual of a null Cox model stratified by site (Nelson–Aalen hazard, Breslow ties), which gives the stratified log-rank score. The statistic is *T* = ∑_*i*_ *x_i_r_i_*, where *x_i_* is the share of patient *i* (share sum) or the rank of that share within site (rank sum). Under permutation within site, *T* has a mean of 0 and a variance known in closed form, and *z* is *T* divided by its standard deviation. The rank sum depends only on the order of the shares within site, so it guards against a few large shares driving an association. The null distribution is skewed, so the two-sided p is twice the smaller one-sided p.

The worked example of Fig. 1a was fixed by rule. The string is the ER-enriched string with the largest *|z|* among the phenome-wide associations. The patient is the ER-positive carrier, with at least 3 tiles of the string, whose share is the median of such carriers. The slide is that patient’s slide with the most tiles of the string. The tiles are one random tile of the string and three random tiles of the slide in other tested strings, drawn with a fixed seed. The composition panel shows the patient’s 8 commonest strings and those of the four tiles.

### Saddlepoint null

Shuffling the trait within site gives the share sum a distribution whose shape is known. For a binary trait, each site contributes the sum of the shares of a random set of its patients, as many as it has cases. The saddlepoint approximation computes the far tail of that distribution from its shape, where direct shuffling would need billions of draws to see a single value as extreme as the observed one.

For binary traits, the p-value is the Lugannani–Rice approximation[51, 52] applied to the exact cumulant generating function of the statistic. Within a site, the statistic is the sum of *x* over *k* cases drawn without replacement. Its generating function is computed with elementary symmetric polynomials, and sites are independent. The approximation is exact at the edges of the support. For continuous and survival traits, the Lugannani–Rice approximation is applied to a sum in which each residual is drawn independently from its site, moment-matched to the permutation distribution. Near the center of the distribution the normal tail is used, and every tail is capped by Cantelli’s bound[53], 1*/*(1 + *z*^2^).

### Exact permutation test

Labels were permuted within site on a GPU, and the Monte Carlo p counts the observed statistic among the draws. For the 43 traits, the number of draws was raised in three steps. Each step gives at least 100 draws beyond the observed value over the range of p that it checks. All strings received 10^6^ draws (p down to 2 *×* 10*^−^*^4^). In four traits (ER by IHC, stage III–IV, age and progression-free interval), the strings with *p <* 10*^−^*^3^ received 10^8^ draws (p down to 2 *×* 10*^−^*^6^). Up to 20 strings per trait and statistic, within a factor of 3 of the phenome-wide threshold, received 4 *×* 10^9^ draws, which gives about 210 draws beyond the observed value at 1.05 *×* 10*^−^*^7^.

### Significance and multiple testing

For a binary trait, a string is associated when its share sum passes the threshold with its saddlepoint p. For a continuous trait, the share sum and the rank sum must both pass with the same sign. For a survival trait, both sums must pass by the exact test, within the trait. An association is enriched when the string is more common in cases, with larger values or with events, and depleted when it is less common. Thresholds are Bonferroni 5% within each trait, and phenome-wide over all tests of all traits (474,643 tests, 1.05 *×* 10*^−^*^7^).

The 43 clinical traits, the 239 mutated genes and the 17,172 expressed genes are three families of tests. Each family has its own Bonferroni 5% threshold over all its tests, so the family-wise error rate is controlled within each. Each family answers its own question. The 43 traits test the method, because their associations can be checked. They include a negative control, 8 traits with labels in independent cohorts and 11 tasks with baselines trained for each trait, and their threshold is within reach of exact permutation. The mutated genes test how selective the scan is on a larger set of traits of one kind (Supplementary Note 1 and Supplementary Fig. 1). The expressed genes test the scan at scale. Within a family, the traits are every trait of their source that passes the floor, and the 11 prediction tasks are established ones.

Strings that occur in the same patients can carry one signal, as nearby genetic variants do. The phenome-wide associations of each trait were therefore clumped as in a GWAS. In order of p, the strongest string leads, and every remaining associated string whose share correlates with the lead’s at *r*^2^ *≥* 0.1 over the 1,062 patients joins it. Each lead is an independent signal. The 2,596 associations formed 638 signals, and the 1,122 strings, each placed by its smallest p over the traits, formed 208 groups. With Spearman correlation in place of Pearson the counts were 435 and 203, and at *r*^2^ *≥* 0.5 they were 2,254 and 952.

The genomic inflation factor *λ* of a trait is the median over its strings of the *χ*_1_^2^ quantile of the two-sided p, divided by the median of *χ*_1_^2^ (0.455).

### Calibration and accuracy of the null

Null scans permute the trait within site, 20 times for each binary trait and 100 times for each continuous or survival trait. We report the share of null scans with any association and the observed over expected counts of p-values below 10*^−^*^3^ to 10*^−^*^6^. Under each trait’s significance rule, 6.0% of binary null scans, 0.25% of continuous null scans and 0.5% of survival null scans found an association. The binary rate is consistent with 5% (binomial test, *p* = 0.17). The 29 binary null scans with an association held 31 associations, spread over 18 of the 24 binary traits, with at most 3 scans in one trait. With the normal approximation, continuous traits found an association in 0.5% of null scans. Below *p* = 10*^−^*^6^, the binary saddlepoint gave 9 null p-values for the share sum and 10 for the rank sum, against 4.8 expected, and the normal approximation gave 1,360. For survival traits the normal approximation of the share sum gave 255 times the expected number. The observed over expected counts of null *p <* 10*^−^*^3^ and *p <* 10*^−^*^4^ were 0.59–0.88 for the share sum and 0.71–1.00 for the rank sum (Fig. 2c). Among carriers, shares are heavy-tailed, with a skewness of 10–19 for the strings at the 10th, 50th and 90th percentiles of carriers.

Accuracy is measured as *e* = log_10_(*p*_saddlepoint_*/p*_exact_), on strings with an exact *p ≤* 0.01 and at least 100 draws beyond the observed value. For the binary share sum, the median *|e|* was 0.010 down to *p* = 2 *×* 10*^−^*^6^. Around the phenome-wide threshold, the 195 binary strings checked had saddlepoint p from 3.3 *×* 10*^−^*^8^ to 2.9 *×* 10*^−^*^7^ and showed no bias. The 40 strings of continuous traits (21 share sum, 19 rank sum) had saddlepoint p from 6.8 *×* 10*^−^*^8^ to 3.0 *×* 10*^−^*^6^. Their saddlepoint p was too large by a median factor of 1.18 for the share sum and 1.24 for the rank sum.

### Replication in unseen sites

For each fold, the scan was repeated on the three training folds, with the inner-validation fold left out. It used the patients of the sites that can inform the trait within those folds, and the exact test with 10^6^ draws. Associations were found at Bonferroni 5% within the trait and fold, under the trait’s significance rule. They are distinct from the phenome-wide associations of the full cohort, which use every patient. Each association was then tested with the share sum in the held-out fold by the exact test with 10^5^ draws, one-sided in the direction of discovery. The codebook is the one fitted on all TCGA tiles with no label, so the held-out fold withholds its labels while its tiles took part in the codebook fit. Results are pooled over the 5 folds. We report the share of associations that keep their direction with its Wilson 95% interval, the share that keep their direction and reach one-sided *p <* 0.05, and the binomial test of the same-direction share against 0.5.

### Replication in independent cohorts

External tiles were coded with the frozen TCGA 3-byte codebook. As a check of the coding step, the same code applied to 200,000 TCGA tiles reproduced every stored string. Shares were computed as for TCGA, and tiles whose string lies outside the TCGA vocabulary count in the denominator. An association is testable if at least 5 external patients carry its string. It is tested with the share sum, one-sided in the TCGA direction, by the exact test with 10^6^ draws within site (the 15 sites of CPTAC-BRCA and the one site of BCNB).

The matched TCGA traits are the clinical fields for ER, PR, HER2 (IHC), lobular against ductal histology, nodal status and age, and the PAM50 runs for LumA and Basal. Here HER2 and histology take the clinical-table fields in place of the labels of Thennavan et al.[22]. A pair of trait and cohort with at least 10 testable associations replicates if its same-direction share exceeds that of the non-significant TCGA strings (one-sided binomial test, Bonferroni over pairs). Nine of the 11 pairs have at least 10 testable associations. The other two are HER2 in BCNB, with 0 phenome-wide associations in TCGA, and nodal status in BCNB, with 1.

As a sensitivity analysis, associations found within the trait were more numerous and gave the same result for 8 of the 9 eligible pairs. The exception is age in CPTAC-BRCA, where 11 of 12 testable associations kept their direction (*p* = 0.0057, just above the Bonferroni threshold of 0.0056) and the phenome-wide associations replicated (10 of 10).

### Predictors of replication

Three properties of an association were tested as predictors of replication. They are its strength in discovery (*|z|*), the number of TCGA patients who carry its string (on a log scale) and the orientation stability of the string. Stability is the product over the string’s parts of the share of the codeword’s tiles that keep it under one symmetry. Two sets of associations were used, the 11,714 checks in unseen sites and the 2,152 phenome-wide associations of the 11 pairs of trait and cohort. Each outcome (testable, same direction, and same direction with one-sided *p <* 0.05) was fitted by a logistic model on the three properties with one intercept for each trait or pair, in which *|z|* was standardized. Traits or pairs whose outcome did not vary were left out.

Within each trait or pair, from the weakest quarter of *|z|* to the strongest, the share of associations testable in the cohorts rose from 19% to 44%, and the share of testable ones that reached one-sided *p <* 0.05 rose from 38% to 47%. Their share that kept the TCGA direction fell from 90% to 80%. In unseen sites the share that kept its direction stayed at 94–97% in every quarter, and the share that also reached *p <* 0.05 rose from 65% to 77%. In the models, *|z|* raised the odds of being testable (log odds ratio 0.28 per standard deviation, 95% interval 0.17–0.38) and of reaching *p <* 0.05 (0.20 in the cohorts and 0.25 in unseen sites). It lowered the odds of keeping direction in the cohorts (*−*0.36, *−*0.59 to *−*0.13) and was unrelated to direction in unseen sites (0.00, *−*0.10 to 0.11). More carriers and higher stability raised the odds of every outcome except reaching *p <* 0.05 in the cohorts, where carriers had no clear effect.

### Orientation analysis

The sample is 200 random slides with 100 random tiles each. Each tile was re-read at its stored coordinates and embedded under the 8 symmetries of the square. The identity view reproduced the stored embedding (median cosine 0.99999994). We measured the agreement of the string and of each part with the identity view, and the number of distinct strings per tile. We also measured the variance within a tile along each principal axis, the displacement relative to the distance to the codewords, and stability by string frequency. The margin of a part is its squared distance to the second-nearest codeword minus that to the nearest. The orientation-averaged embedding is the mean of the 8 views, rescaled to their mean norm.

For averaged strings on all TCGA tiles, every tile was re-read at its stored coordinates and embedded under the 8 symmetries, with rotations and flips applied on the GPU to the encoder’s transformed batch. For each slide, the identity view had to match the stored embedding with a median cosine of at least 0.999, and the GPU views had to match the views of the sample above. The codebooks use the same settings as the current ones. Coverage, agreement of other encoders and the 11-task scan were computed as for the current strings. A gain or loss is an AUROC above or below the 95% interval of the current strings. Embedding took about 34 hours on two GPUs.

### Agreement of other encoders

Agreement asks whether a second encoder also finds the tiles of a string alike. For a covered test tile, it is the cosine between the tile’s embedding in the other encoder and the mean embedding of its string’s training tiles, both centered on the training mean. It is averaged within patient and then over patients. Agreement is reported as a descriptive measure, with bootstrap intervals and seed noise. GigaPath and Virchow2 are the primary encoders. UNI v2 shares the lineage of CONCH v1.5, and CTransPath was trained with a recipe outside the DINOv2 family.

### Dependence on the encoder

For each of the four other encoders, the embedding of a CONCH tile is the mean of the encoder’s tiles whose center lies inside it. At most 0.2% of tiles have none. They are left out of the codebook fit and coded from a zero vector. A 3-byte codebook (3 parts of 256 codewords, 25 iterations) was fitted on 400,000 tiles drawn at random, and every tile was coded. Virchow2’s 2,560 dimensions were padded with two zero columns to divide into 3 parts, which changes no distance. CONCH v1.5 was fitted the same way as a control, and it matched the codebook fitted on every tile (ER AUROC 0.865 against 0.861).

ER and lobular against ductal histology were then analyzed on the strings of each codebook, with the scan, null, replication and association score of the main analysis and the exact test with 10^6^ draws (Extended Data Table 5). For ER, Virchow2 reached an AUROC of 0.830 with 212 associations, against 357 for CONCH v1.5, and GigaPath, UNI v2 and CTransPath reached 0.76–0.78 with 23–38. For lobular against ductal histology, Virchow2 reached 0.890 with 206 associations, against 643, followed by CTransPath (0.853), GigaPath (0.816) and UNI v2 (0.741). Coverage fell from 0.80 to 0.37–0.61, and the share of associations that kept their direction in unseen sites fell from 85–90% to 55–80%.

### Codebook fitted on other studies

Tiles were sampled from the five external studies with no label. Codebooks were fitted on all 31 subsets of the studies, with all tiles and with 0.4 million tiles. TCGA was coded with each fit and scored for coverage and agreement against TCGA refits. For the chance level of agreement, the strings of the CAMELYON16 fit (all tiles) were shuffled across TCGA tiles, which keeps the number and sizes of strings, and scored the same way. The prediction tasks were rerun on the strings of the external codebook with the same permutation and fold streams.

### Site audit

A string is site-marked if its share differs across training sites (Kruskal–Wallis test, false discovery rate (FDR) 5%). Each prediction score is reported with all strings, with the site-marked strings removed and with the site-marked strings alone. Site-marked strings made up 57–73% of the strings a score used and carried 65–77% of its weight. Most strings vary by site, so the mark covers far more strings than the artifacts among them. For ER, AUROC fell from 0.861 to 0.852 when they were removed, and the site-marked strings alone gave 0.854, so the label signal lies on both sides of the mark. Site in a score beyond the label is the partial *R*^2^ of site for the ranked test score given the label, compared with a permutation null. Every test score is read on sites that no model saw.

### Somatic mutations

A gene is mutated in a patient who has a non-silent mutation in it in the primary tumor, with an MC3[54] filter of PASS, wga, native_wga_mix or nonpreferredpair. It is unmutated in a patient who has exome data and no such mutation. This is the rule of the TP53, PIK3CA and CDH1 tasks. Silent, intronic, UTR, flank, RNA, IGR and splice-region variants are left out. A gene is scanned if it keeps at least 20 mutated and 20 unmutated patients among those its sites can inform, the floor of the other binary traits. This holds for 239 of the 245 genes with at least 20 mutated patients.

Scans use the share sum and the saddlepoint, with 20 permutations of the label within site per gene. Of 4,780 permuted scans, 121 (2.5%) had an association within the gene. Against the exact permutation test at 10^7^ draws, on 3,424 strings with a saddlepoint *p <* 10*^−^*^3^, the median error in log_10_ *p* was 0.014 and the 95th percentile 0.12. Tumor mutation burden is the number of non-silent mutations. Hypermutated patients have more than the third quartile plus 3 interquartile ranges (205 mutations, 45 patients). Replication in unseen sites follows the scan of Fig. 4a, with the saddlepoint in both discovery and test.

### Transcriptome-wide scan

Expression values come from the batch-corrected PanCanAtlas RNA-seq matrix (EBPlusPlusAdjustPANCAN_IlluminaHiSeq_RNASeqV2, 20,531 genes)[28], with one primary-tumor aliquot per patient (1,060 of the 1,062 patients). The 13 aliquots marked do-not-use in the PanCanAtlas sample-quality table were left out, which leaves 1,047 patients. For each gene, over the patients with a value, the top third (at or above the 2/3 quantile) is labeled 1 and the bottom third (at or below the 1/3 quantile) is labeled 0. The middle third is left out. Binary traits are used because the binary saddlepoint is the one checked against the exact test at the threshold (Fig. 2d). A gene is scanned if its two cuts differ, neither group holds more than 35% of the patients, and at least 20 cases and 20 controls remain among the patients its sites can inform. Ties at a cut, mostly in genes that are zero in many tumors, can enlarge a group. In all, 17,172 genes are scanned, with a median of 680 patients tested per gene.

The scan uses the share sum and the binary saddlepoint, on the strings with at least 20 carriers among the gene’s tested patients. The threshold is Bonferroni 5% over all 158,187,097 tests of the genes, 3.2 *×* 10*^−^*^10^. Of the 118,949 associations, 67,397 are enriched in the top third and 51,552 depleted. The six most significant genes are KIF2C, AURKA, MYBL2, PDGFD, GSG2 and MCM10 (smallest p 2.6 *×* 10*^−^*^42^). The string associated with the most genes, ZWRl, is associated with 2,056 of them, enriched in the top third in 882 and depleted in 1,174.

For the null, each gene’s label was permuted 20 times within site, and each permutation was scanned like the true label (343,440 scans). Null p-values below 10*^−^*^6^ were kept one by one, so that null associations at the threshold can be counted. Below 10*^−^*^6^, 10*^−^*^7^, 10*^−^*^8^ and 10*^−^*^9^ the null scans had 3,023, 279, 17 and 1 tests, against 3,164, 316, 32 and 3.2 expected. The null p-values are therefore accurate or conservative down to the threshold.

The exact check covers strings whose saddlepoint p lies within a factor of 3 of the threshold. In the whole scan, 44,551 strings in 6,093 genes lie in that range. Four of these genes were drawn at random, with at most 20 strings per gene. They have 2–11 such strings each, 19 in all, and each string was tested with 10^11^ within-site permutations. At this depth, a p at the threshold has about 15 draws beyond the observed value (6–52 for the 19 strings), fewer than the 100 that the accuracy measure of the 43 traits requires. Each string is therefore read by whether its saddlepoint p lies in the 95% Poisson interval of its exact p, which held for all 19. The 19 strings are also pooled. Their draws beyond the observed value sum to 428, against the 426 implied by their saddlepoint p (*pB/*2 each, for *B* draws). Both tests find the same 7 associated strings. The check took 16 GPU-hours on two GPUs.

Replication in unseen sites uses associations on 3 training folds at Bonferroni 5% within the gene, checked in the held-out fold by the one-sided saddlepoint p, as for somatic mutations. The direction was kept in 94% of 1,637,432 checks in the 6,273 genes with an association at the threshold, and in 83% of 131,610 checks in the other genes.

For the adjusted scan (Fig. 6c), each gene’s expression, as log_2_(1+*x*), was regressed on site and three covariates over the 990 patients with all of them, and the residual took the place of expression in the tertile labels. The covariates are a proliferation index, the mean *z* score of the 11 proliferation genes of PAM50[31], tumor purity from ABSOLUTE[32] in the PanCanAtlas, and the leukocyte fraction of the prediction task[38]. Proliferation correlates little with purity (Spearman 0.07) or leukocyte fraction (0.12), and purity and leukocyte fraction correlate at *−*0.74. The 11 genes of the index were left out, which leaves 17,161 genes, a median of 659 patients tested per gene and a threshold of 3.3 *×* 10*^−^*^10^ over 153,677,180 tests. Two null scans of every gene, 307 million tests in all, found 0 associations at the threshold, where 0.1 were expected, and 8 null p-values below 10*^−^*^8^ against 3.1 expected. Associations found on training folds in the 1,009 genes with an adjusted association kept their direction in held-out sites in 91% of 73,790 checks. Among the 291 genes whose expression correlates with the index at *|ρ| >* 0.6, associations fell from 26,367 to 28, and among the 9,609 genes at *|ρ| ≤* 0.2 from 10,742 to 666.

For pairs of genes, 5,000 random pairs and four genes against the clinical trait they encode were each scanned on disjoint halves of the patients, with the 20 splits of the 43 traits (Cross-trait concordance). The result is compared with the Spearman correlation of the two labels over the patients labeled for both. The values are 0.51 for ESR1 and ER, 0.48 for PGR and PR, *−*0.32 for CDH1 and lobular histology, and 0.02 for ERBB2 and HER2 by IHC, a trait with 0 phenome-wide associations. As a control, both labels were permuted together within site. Over the random pairs, the control has a mean of 0.000, an SD of 0.005 and a largest absolute value of 0.020. With the same permuted labels on the same patients, the correlation of string *z* follows the label correlation (Spearman 0.99), as for the 43 traits.

Compute time is the process time of each gene’s scan on one core, summed over genes, in a run of the scan alone with 16 workers, as for the 43 traits. It was 25.0 CPU-hours (median 4.2 s per gene, 1.7 hours of wall time). The 43-trait timing covers two statistics per trait (share sum and rank sum), and the genes need the share sum alone. The measured time therefore lies below the 34 CPU-hours projected in Fig. 1c. The full run, with null scans and replication, used 100 workers on 56 physical cores (13.7 hours of wall time). Each worker ran slower there, and the scan took 79.7 CPU-hours, the null scans 1,086 and replication 165.

### Cross-trait concordance

The label correlation of a pair of traits is the correlation of the two labels over the patients labeled for both (phi for binary pairs). On the same patients, the Spearman correlation of string *z* between two traits reflects the labels as well as any shared signal. Both *z* are sums over the same patients, so when there is no signal their correlation over strings equals the correlation of the two traits’ residuals. We confirmed this by permuting the labels of all traits together within site, which keeps the correlations among labels and breaks any link to tissue. The correlation of string *z* then follows the label correlation, with Spearman 0.87 over all 902 pairs and 0.99 over the 253 pairs of traits with an association.

Traits are therefore compared on disjoint halves (Fig. 3b,c). In each of 20 random splits, the patients of every site are divided into two halves, with one split for all traits. Each trait is scanned in each half on its tested patients there, with the residual recomputed, for strings with at least 10 carriers. For a pair of traits, we take the Spearman correlation of *z* of one trait in one half with *z* of the other trait in the other half, over the strings tested in both (at least 30). It is averaged over the two assignments and over the splits. This correlation tracks the label correlation, with Spearman 0.90 over the 91 pairs of task runs, 0.83 over the 253 pairs of the 23 traits with an association, and 0.67 over all 902 pairs. The control repeats the analysis with the labels permuted together within site. Over the 902 pairs it has a mean of 0.001, an SD of 0.006 and a largest absolute value of 0.036.

The split-half reliability of a trait’s profile is the same correlation between its own two halves. It is 0.15–0.62 (median 0.26) for the 23 traits with an association, 0.08 at the median of the other 20, and at most 0.029 in absolute value with permuted labels. The geometric mean of two reliabilities bounds the disjoint-halves correlation of the pair. For example, ER against PAM50 Basal gives *−*0.54, at the bound of 0.54 set by reliabilities of 0.52 and 0.56. Age against postmenopausal status gives 0.21, with reliabilities of 0.24 and 0.20.

### Prediction and baselines

String effects come from a site-adjusted logistic likelihood-ratio scan on the training folds. The score of a patient is the sum of effect times share over the strings with p below a threshold, and the threshold is chosen by AUROC on the inner-validation fold. AUROC is computed on the pooled test folds, with paired patient bootstraps (2,000 resamples) against the baselines.

The baselines are mean pooling and gated ABMIL[6] on the same CONCH v1.5 embeddings and folds. Each task receives the same recipe of 40 fits. A model is trained for each of the 5 test folds on the other folds, as for SlideWAS, so every test patient is scored by a model that never saw their site. Each fold is first fitted with 4 settings at one seed (20 fits), a learning rate of 10*^−^*^4^ or 5 *×* 10*^−^*^4^ crossed with a weight decay of 10*^−^*^4^ or 10*^−^*^2^. Training uses AdamW, one patient per step and class-weighted cross-entropy for at most 100 epochs, and it stops after 10 epochs with no drop in the inner-validation loss. The setting with the highest inner-validation AUROC is kept (the first in case of a tie), as SlideWAS chooses its p threshold on inner validation. The kept setting is then fitted with 4 more seeds (20 fits), and test AUROC is averaged over the 5 seeds. Averaging is needed because one seed moves AUROC by as much as the gaps compared. Over the 10 binary tasks, the range of test AUROC across seeds has a median of 0.015 for mean pooling and 0.013 for ABMIL, and reaches 0.041 and 0.058. The scan is deterministic and runs once.

### Compute cost

All timings come from one machine with 112 cores and 2 RTX 6000 Ada GPUs. Embedding the tiles is common to all methods and is left out of every cost. Fitting the codebook and coding all tiles took 428 s of wall time on 24 threads, so at most 2.9 CPU-hours. The scan is timed in CPU-seconds per trait on one core, with a median of 7.2 s over the 32 clinical fields (range 0.06–26 s). ABMIL is timed as the wall time per fit on one GPU (median 47.7 s over 50 fits) times the 40 fits of the baseline recipe (Prediction and baselines). Its time grows with the number of patients, the tiles per slide and the length of the embedding. Mean pooling uses the same recipe of 40 fits per trait, each a linear head with dropout on the patient’s mean embedding. A fit is timed on one CPU core (one thread) from building the model to the predictions of the test fold, with a median of 1.83 s over 40 fits. The same fit took 3.9 s on one GPU, so the CPU time is used. Each patient’s mean is computed once from the stored embeddings, which takes 4.5 s for all 4,074,948 tiles and is included. The exact test is timed in GPU-seconds per 10^8^ draws.

For *L* traits (Fig. 1c), the cost of the scan, of mean pooling and of ABMIL is *L* times the cost per trait, plus the one-time coding (scan) or averaging (mean pooling). At 43 traits this gives about 5 CPU-minutes of scanning after 2.9 CPU-hours of coding, 52 CPU-minutes for mean pooling and 23 GPU-hours for ABMIL. Mean pooling costs less than coding and scanning up to about 160 traits. At 17,172 traits the scan is projected at about 34 CPU-hours (37 with the one-time coding), mean pooling at about 350 CPU-hours and ABMIL at about 9,100 GPU-hours.

Each baseline is drawn as a band in Fig. 1c, and each projection assumes one model per trait. The upper edge is the 40-fit recipe, which produced the out-of-fold AUROC of Extended Data Table 4. The lower edge is the fewest fits that still give an out-of-fold AUROC, one per fold with fixed settings and one seed. These 5 fits cost an eighth as much, about 44 CPU-hours for mean pooling and 1,100 GPU-hours for ABMIL at 17,172 traits. With them, mean pooling costs less than coding and scanning up to about 5,400 traits. A closed-form fit, such as one ridge regression for all traits, or a model with one output per trait[8, 9] would cost less again. Each of these returns one predictor per trait, and the scan returns a p-value for every string in one deterministic pass.

For the exact test, each trait has *K* tests (11,038, so *N* = *KL* tests in all, 474,643 over 43 traits), and a phenome-wide association needs a p of at most 0.05*/N* . A two-sided Monte Carlo p is at least 2*/B* for *B* draws, so an association needs at least *B* = 2*N/*0.05 draws per trait. *N* grows with the number of traits, and so does the cost per trait. That cost is a first pass of 10^6^ draws on all strings (median 38 GPU-seconds), then *B −* 10^6^ further draws on the strings in the tail (83 GPU-seconds per 10^8^ draws, the median of four traits). This is a lower bound, since reliable associations need more draws than the minimum. At 17,172 traits (*N ≈* 1.9 *×* 10^8^) it gives at least 7.6 *×* 10^9^ draws per trait, about 30,000 GPU-hours in all.

### Statistics and reproducibility

Intervals are bootstrap percentile intervals over patients (2,000 resamples) or Wilson intervals for proportions. Every random stream has a named seed, and every output carries a provenance record (code commit, configuration hash and input hashes). The software is Python 3.11, FAISS 1.16 and statsmodels, with versions pinned in the repository.

### Use of large language models

We used large language models from Anthropic (Claude Opus 5.5, Claude Sonnet 5.5 and Claude Haiku 5.5) through the Claude Code tool. They helped write and test the analysis code, draft and edit the manuscript text and figure scripts, and search for and check references. The authors directed every analysis and reviewed every change to the code and text. Each number in the paper was checked against the outputs of the code, and each reference against its source. The authors take full responsibility for the content of the paper.

## Supplementary information

Supplementary Notes 1–5 cover somatic mutations scanned on their own, codebooks fitted on other studies, tile orientation, k-means clusters in place of strings, and clusters and tests as in histomorphological phenotype learning. A Reporting Summary accompanies the paper.

## Acknowledgements

The results shown here are in part based upon data generated by the TCGA Research Network (https://www.cancer.gov/tcga). Data used in this publication were generated by the National Cancer Institute Clinical Proteomic Tumor Analysis Consortium (CPTAC).

## Declarations

### Ethics approval

This study used only public, de-identified data, which fall outside the definition of human subjects research and need no institutional review board approval.

### Data availability

TCGA-BRCA slides and clinical data are available from the Genomic Data Commons[55] (https://portal.gdc.cancer.gov), and the TCGA label files from the PanCanAtlas publication page (https://gdc.cancer.gov/about-data/publications/pancanatlas). Histologic type and PAM50 subtypes are in Data S1 of [22]. CPTAC-BRCA slides are available from The Cancer Imaging Archive[56] (https://doi.org/10.7937/TCIA.CAEM-YS80), and the CPTAC-BRCA labels from cBioPortal[57–59] (study brca_cptac_2020, https://www.cbioportal.org). CAMELYON16 and CAMELYON17 are available from the GigaScience database (https://doi.org/10.5524/100439). BCNB (https://bupt-ai-cz.github.io/BCNB/) and HEROHE (https://ecdp2020.grand-challenge.org/) are available after registration.

### Code availability

The code is available at https://github.com/Steven-N-Hart/SlideWAS under the MIT License. The repository holds every analysis step, the source data of the figures and tables, and a Dockerfile that builds the pinned environment and runs the tests. Version 1.1.0, the code behind this paper, is archived at Zenodo (https://doi.org/10.5281/zenodo.24725840).

### Author contributions

Contributions follow the CRediT taxonomy. S.H. contributed Conceptualization, Formal analysis, Methodology, Project administration, Resources, Software, Supervision, Writing (original draft) and Writing (review and editing). M.A. and T.T. contributed Conceptualization and Writing (review and editing).

## Extended Data

**Extended Data Fig. 1.**
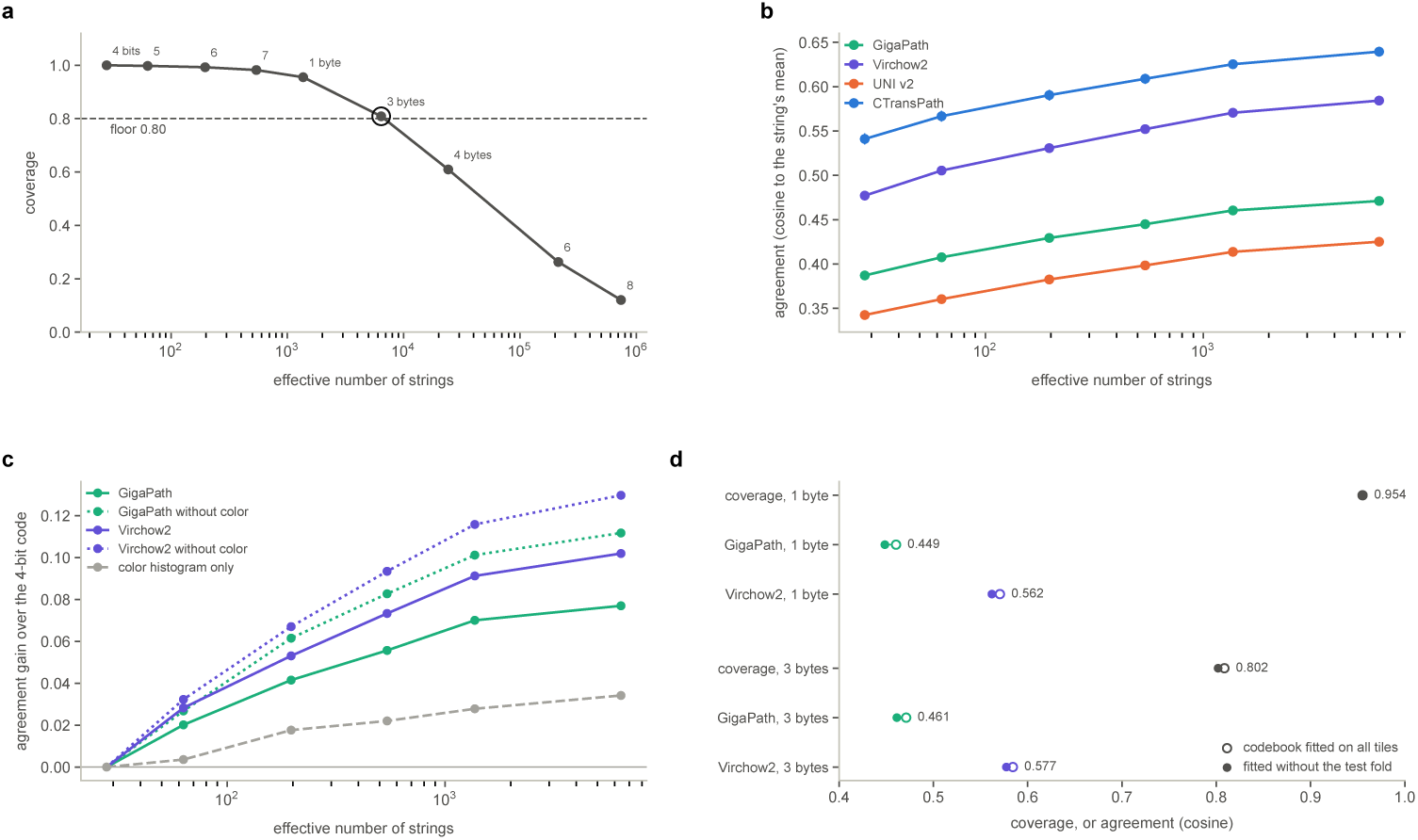
Choice of string length. **a**, Coverage against the effective number of strings for product-quantization codes from 4 bits to 8 bytes. Coverage is the share of a patient’s tiles whose string has at least 20 carriers, measured out of fold. Dashed line, floor of 0.80. Ring, the 3-byte code. **b**, Agreement of four other encoders with the grouping, as the cosine of a tile’s embedding to the mean of its string, for codes from 4 bits to 3 bytes. Bars, 95% bootstrap intervals. **c**, Gain in agreement over the 4-bit code (1 million tiles), with and without the linear color component of the embedding. Dashed lines, the color histogram alone. **d**, Codebook fitted with and without the test fold, for the 1-byte and 3-byte codes. Open symbols, fitted on all tiles. Filled symbols, fitted without the test fold (value printed).

**Extended Data Fig. 2.**
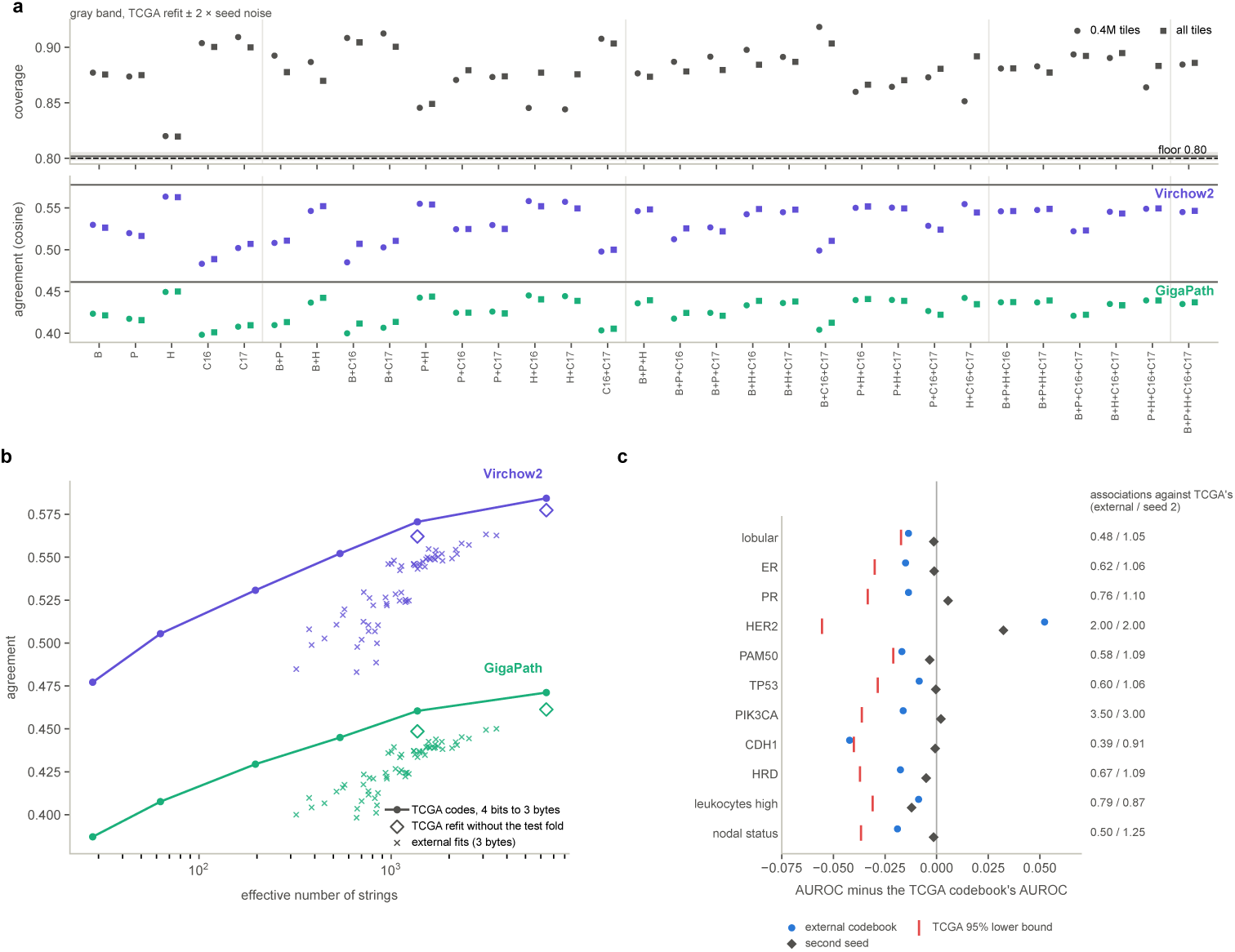
A vocabulary fitted on other studies codes TCGA more coarsely and agrees less with other encoders. **a**, Coverage (top) and agreement of GigaPath and Virchow2 (bottom) of TCGA tiles under codebooks fitted on each of the 31 subsets of the five external studies (B for BCNB, P for CPTAC-BRCA, H for HEROHE, C16 for CAMELYON16 and C17 for CAMELYON17), with 0.4 million tiles (circles) or all tiles (squares). Vertical lines separate subsets of 1 to 5 studies. Line and gray band, the TCGA refit and 2 times its seed noise. **b**, Agreement against the effective number of strings for external fits (crosses), TCGA codes (line) and TCGA refits without the test fold (diamonds). **c**, AUROC on the 11 prediction tasks with a codebook fitted only on other studies (BCNB, CPTAC-BRCA, HEROHE, CAMELYON16 and CAMELYON17) and with a second TCGA seed, minus the AUROC of the TCGA codebook. Red bars, lower end of its 95% interval. Right, associations as a share of those of the TCGA codebook (external codebook / second seed).

**Extended Data Fig. 3.**
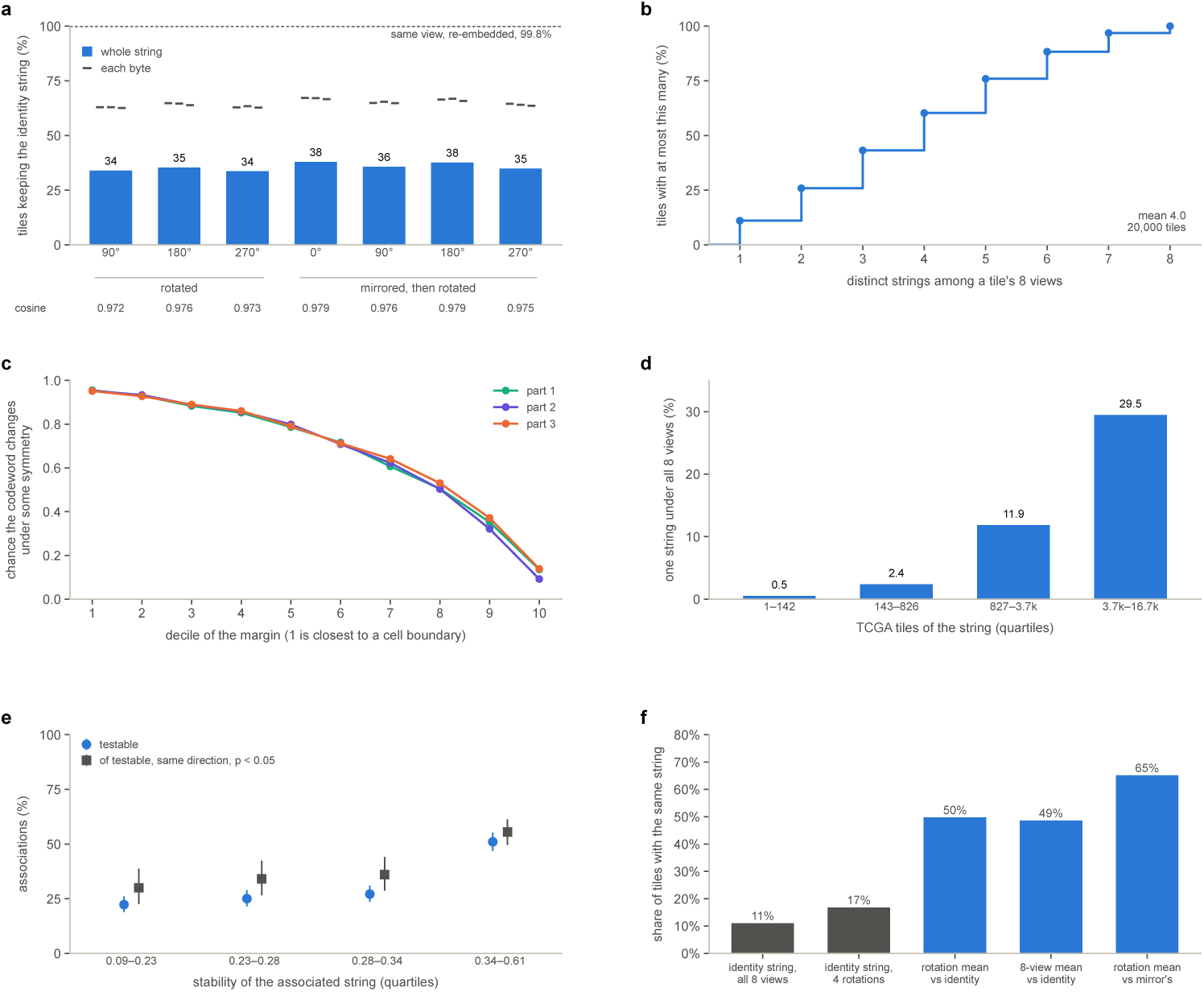
Orientation moves tiles across codeword cells. 20,000 TCGA-BRCA tiles were embedded again with CONCH v1.5 under the 8 symmetries of the square (identity, 3 counter-clockwise rotations, and the mirror image under 4 rotations). **a**, The share of tiles whose 3-byte string under each other symmetry is that of the identity view (bars), and the same for each byte (ticks). Bottom row, the median cosine between each view’s embedding and the identity view’s. Dashed line, the identity view embedded again gives the stored string for 99.8% of tiles. **b**, The share of tiles with at most that many distinct strings among their 8 views. **c**, Chance that a part’s codeword changes under some symmetry, by decile of its margin (Methods), for each part. **d**, The share of tiles that keep one string under all 8 views, by quartile of the identity string’s tile count. **e**, Phenome-wide associations of the 11 pairs of trait and cohort of Fig. 4b, by quartile of their string’s stability under the 8 views (Methods). Dots, the share testable in the cohort. Squares, the share of those that keep their direction at one-sided *p <* 0.05. Lines, 95% Wilson intervals. **f**, Share of tiles that keep the identity string under all 8 views or under the 4 rotations, whose mean embedding over the 4 rotations or over all 8 views gives the identity string, and whose rotation mean gives the same string as that of its mirror image.

**Extended Data Table 1.** Associations and replication for every trait. The 43 traits in the order of Fig. 3a, smallest p first. Group, the kind of variable. Tumor marks the 11 prediction tasks, and record marks fields about the record or its collection. *n*, patients. Tested, strings with at least 20 carriers among them. In trait, associations at Bonferroni 5% within the trait. Phenome-wide, associations at 1.05 *×* 10*^−^*^7^, Bonferroni 5% over all 474,643 tests. Held out, associations found on 3 training folds (Bonferroni 5% within the trait) and tested in the held-out fold, whose sites gave discovery no label, summed over the 5 folds. Same direction, the share of them that keep their direction, in % (Wilson 95% interval). *p <* 0.05, the share that keep their direction and reach one-sided *p <* 0.05 in the held-out fold, in % (5% expected by chance). n.a., survival traits are tested by the exact test within the trait. *^†^*, label from Thennavan et al.[22] in place of the TCGA clinical table.

| Trait | Group | Kind | *n* | Tested | In trait | Phenome-wide | Held out | Same direction | *p*<0.05 |
|---|---|---|---|---|---|---|---|---|---|
| lobular (re-review)<sup>†</sup> | tumor | binary | 796 | 10,787 | 643 | 444 | 1,629 | 98 (97–99) | 78 |
| PAM50 Basal<sup>†</sup> | tumor | binary | 989 | 12,533 | 632 | 395 | 1,397 | 97 (96–98) | 76 |
| lobular vs ductal | pathology | binary | 910 | 11,906 | 611 | 397 | 1,442 | 98 (97–98) | 76 |
| PAM50 LumA<sup>†</sup> | tumor | binary | 996 | 12,639 | 891 | 563 | 2,197 | 97 (97–98) | 79 |
| PR (IHC) | pathology | binary | 987 | 12,596 | 268 | 141 | 571 | 94 (92–96) | 63 |
| ER (IHC) | pathology | binary | 987 | 12,578 | 429 | 243 | 985 | 93 (92–95) | 63 |
| TP53 | tumor | binary | 973 | 12,480 | 408 | 210 | 829 | 96 (94–97) | 69 |
| leukocytes high | tumor | binary | 1,026 | 12,936 | 125 | 58 | 237 | 97 (94–99) | 68 |
| age | demographics | continuous | 1,054 | 13,161 | 21 | 14 | 48 | 100 (93–100) | 79 |
| CDH1 | tumor | binary | 963 | 12,392 | 140 | 49 | 256 | 92 (88–95) | 51 |
| postmenopausal | demographics | binary | 854 | 11,233 | 15 | 7 | 37 | 95 (82–99) | 54 |
| HRD high | tumor | binary | 976 | 12,331 | 101 | 34 | 179 | 92 (87–95) | 54 |
| pN+ | stage | binary | 1,032 | 12,944 | 4 | 1 | 14 | 86 (60–96) | 43 |
| PAM50 LumB<sup>†</sup> | tumor | binary | 968 | 12,510 | 48 | 19 | 86 | 85 (76–91) | 30 |
| pT2-T4 | stage | binary | 1,030 | 13,023 | 38 | 7 | 50 | 92 (81–97) | 40 |
| positive nodes | stage | continuous | 891 | 12,206 | 2 | 1 | 6 | 83 (44–97) | 50 |
| mastectomy | treatment | binary | 683 | 10,107 | 11 | 3 | 28 | 82 (64–92) | 18 |
| stage group | stage | continuous | 1,031 | 12,917 | 5 | 1 | 8 | 88 (53–98) | 38 |
| stage III-IV | stage | binary | 1,022 | 12,797 | 5 | 3 | 10 | 80 (49–94) | 30 |
| pT3-T4 | stage | binary | 1,025 | 12,938 | 8 | 3 | 21 | 86 (65–95) | 33 |
| HER2<sup>†</sup> | tumor | binary | 1,006 | 12,693 | 2 | 1 | 6 | 67 (30–90) | 0 |
| PAM50 HER2E<sup>†</sup> | tumor | binary | 959 | 12,297 | 6 | 1 | 15 | 73 (48–89) | 40 |
| PIK3CA | tumor | binary | 973 | 12,509 | 4 | 1 | 8 | 88 (53–98) | 12 |
| Black vs White | demographics | binary | 700 | 10,298 | 4 | 0 | 24 | 75 (55–88) | 12 |
| axillary dissection | treatment | binary | 692 | 10,356 | 3 | 0 | 9 | 67 (35–88) | 0 |
| pN2-N3 | stage | binary | 1,009 | 12,668 | 1 | 0 | 3 | 33 (6–79) | 0 |
| HER2 (IHC) | pathology | binary | 669 | 8,951 | 2 | 0 | 2 | 50 (9–91) | 0 |
| core biopsy dx | record | binary | 720 | 10,325 | 1 | 0 | 5 | 80 (38–96) | 0 |
| year of diagnosis | record | continuous | 1,052 | 13,152 | 0 | 0 | 8 | 88 (53–98) | 0 |
| DSS | outcome | survival | 937 | 12,259 | 0 | n.a. | 0 | – | – |
| PFI | outcome | survival | 979 | 12,620 | 0 | n.a. | 0 | – | – |
| with tumor | outcome | binary | 819 | 10,993 | 0 | 0 | 1 | 0 (0–79) | 0 |
| OS | outcome | survival | 987 | 12,666 | 0 | n.a. | 0 | – | – |
| pM1 | stage | binary | 532 | 7,422 | 0 | 0 | 0 | – | – |
| prospective | record | binary | 336 | 5,605 | 0 | 0 | 3 | 0 (0–56) | 0 |
| Hispanic | demographics | binary | 449 | 7,225 | 0 | 0 | 0 | – | – |
| margin +/close | pathology | binary | 789 | 10,193 | 0 | 0 | 0 | – | – |
| DFI | outcome | survival | 826 | 10,993 | 0 | n.a. | 0 | – | – |
| other cancer | pathology | binary | 871 | 11,785 | 0 | 0 | 0 | – | – |
| left vs right | control | binary | 1,043 | 13,027 | 0 | 0 | 0 | – | – |
| adj. radiation | treatment | binary | 123 | 1,344 | 0 | 0 | 0 | – | – |
| Asian vs White | demographics | binary | 508 | 7,734 | 0 | 0 | 0 | – | – |
| adj. drugs | treatment | binary | 75 | 514 | 0 | 0 | 1 | 0 (0–79) | 0 |

Somatic mutations scanned on their own are in Supplementary Fig. 1 and the genes of the transcriptome-wide scan in Fig. 6, each with its own threshold.

**Extended Data Fig. 4.**
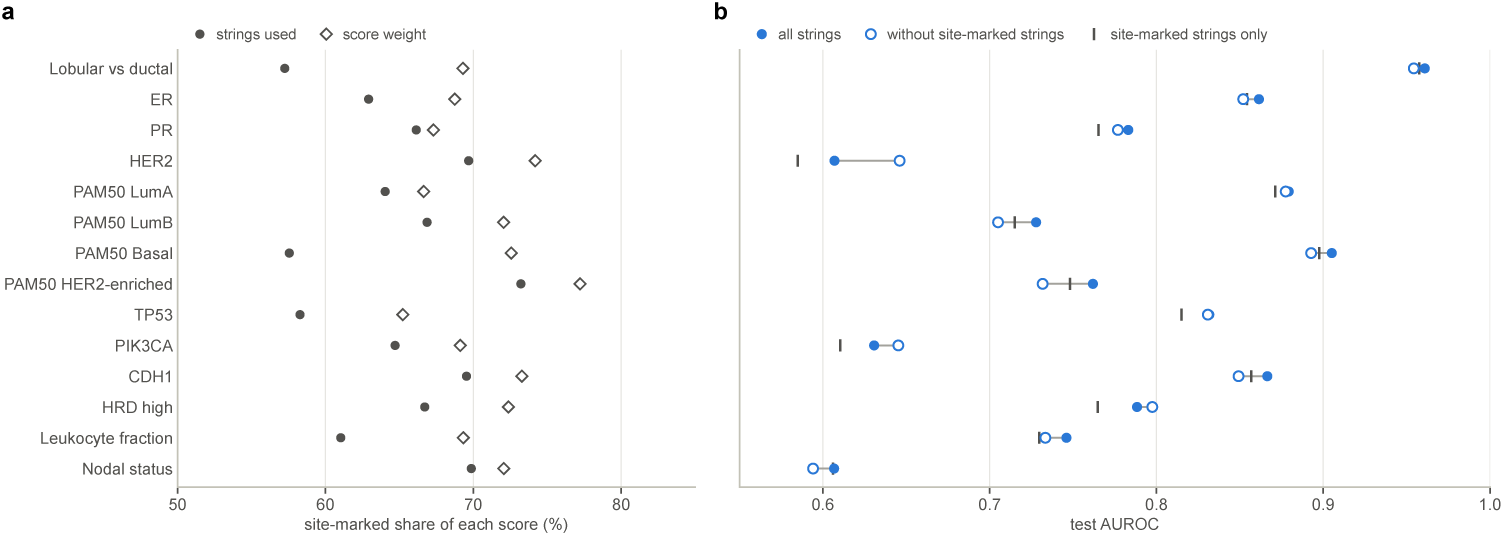
Site-marked strings in the prediction scores. **a**, Site audit of the SlideWAS score of each task. Filled, the share of the strings a score uses that mark site (Kruskal–Wallis across training sites, FDR 5%). Open, the share of the score’s weight they carry, averaged over test patients. **b**, Test AUROC of the same scores on the pooled test folds with all strings (filled), without the site-marked strings (open) and with the site-marked strings alone (tick).

**Extended Data Table 2.** Replication in independent cohorts, by trait. Phenome-wide TCGA associations, coded with the frozen TCGA 3-byte codebook. Testable, carried by at least 5 external patients. Same direction, share of testable associations that keep the TCGA direction (one-sided exact test within site, 10^6^ draws). Baseline, the same share for non-significant TCGA strings. *p*, one-sided binomial test of the same-direction share against the baseline. A pair with at least 10 testable associations replicates at Bonferroni 5% over pairs.

| Trait | TCGA associations | Testable | Same direction, % | Baseline, % | *p* | Replicates |
|---|---|---|---|---|---|---|
| *BCNB (1 site, core-needle biopsies)* |  |  |  |  |  |  |
| ER | 243 | 88 | 91 | 64 | 7.7 × 10<sup>−9</sup> | yes |
| PR | 141 | 51 | 94 | 62 | 1.9 × 10<sup>−7</sup> | yes |
| HER2 | 0 | 0 | – | 54 | – | no |
| Lobular against ductal | 397 | 84 | 85 | 60 | 1.4 × 10<sup>−6</sup> | yes |
| Nodal status | 1 | 1 | 100 | 54 | 0.538 | no |
| Age | 14 | 12 | 100 | 57 | 0.001 | yes |
| *CPTAC-BRCA (15 sites)* |  |  |  |  |  |  |
| ER | 243 | 85 | 85 | 56 | 1.7 × 10<sup>−8</sup> | yes |
| PR | 141 | 52 | 88 | 54 | 1.5 × 10<sup>−7</sup> | yes |
| PAM50 LumA | 563 | 166 | 83 | 60 | 1.2 × 10<sup>−10</sup> | yes |
| PAM50 Basal | 395 | 125 | 82 | 60 | 3.8 × 10<sup>−8</sup> | yes |
| Age | 14 | 10 | 100 | 53 | 0.002 | yes |

The same table for the associations within the trait is in the source data. It has more associations, and 8 of the 9 eligible pairs replicate (CPTAC age, with 11 of 12, falls just short). In CPTAC the label is permuted within each of the 15 sites.

**Extended Data Table 3.** Cohorts. Tiles are 512 px at 20*×*, embedded with CONCH v1.5. Discovery, the codebook, the scan and the held-out-site replication. Replication, coded with the frozen TCGA codebook. Codebook only, tiles used to fit the codebook of Extended Data Fig. 2, with no label.

| Cohort | Use | Patients | Slides | Tiles | Sites | Specimen |
|---|---|---|---|---|---|---|
| TCGA-BRCA | discovery | 1,062 | 1,133 | 4,074,948 | 39 | diagnostic FFPE sections |
| BCNB | replication | 1,055 | 1,055 | 420,688 | 1 | core-needle biopsies |
| CPTAC-BRCA | replication | 198 | 645 | 685,785 | 15 | – |
| HEROHE | codebook only | 508 | 508 | 645,068 | 1 | – |
| CAMELYON16 | codebook only | 399 | 399 | 1,456,368 | 2 | lymph node sections |
| CAMELYON17 | codebook only | 100 | 500 | 1,664,288 | 5 | lymph node sections |

Slides and tiles are counted from the tile index of each cohort, and patients and sites from the slide manifest, for the slides that have tiles (slidewas.steps.tables). Sites are the tissue source sites of TCGA-BRCA, the contributing centers of CPTAC-BRCA (read from the case-ID prefix) and the source sites listed in the manifest of the other cohorts. Of the 198 CPTAC-BRCA patients with tiles, 120 have clinical labels and 118 have an ER label, the cohort of Fig. 4.

**Extended Data Table 4.** Prediction on 11 TCGA-BRCA tasks. Test AUROC on the pooled test folds, every test patient scored by a model that never saw their site, with 95% bootstrap intervals for SlideWAS. Mean pooling and ABMIL (gated) are on the same CONCH v1.5 embeddings and folds, with AUROC averaged over 5 seeds. Δ, SlideWAS minus the baseline, with 95% paired patient-bootstrap intervals (2,000 resamples). PAM50, macro AUROC over the four classes, each against the rest. *n*, patients scored.

| Task | *n* | SlideWAS | Mean pooling | ABMIL | Δ pooling | Δ ABMIL |
|---|---|---|---|---|---|---|
| Lobular against ductal | 824 | 0.961<br>(0.944–0.976) | 0.922 | 0.963 | +0.039<br>(+0.023, +0.057) | −0.003<br>(−0.013, +0.008) |
| ER | 1,011 | 0.861<br>(0.831–0.891) | 0.867 | 0.894 | −0.006<br>(−0.024, +0.011) | −0.033<br>(−0.048, −0.017) |
| PR | 1,008 | 0.783<br>(0.750–0.815) | 0.769 | 0.795 | +0.014<br>(−0.008, +0.036) | −0.012<br>(−0.032, +0.007) |
| HER2 | 1,032 | 0.607<br>(0.551–0.658) | 0.624 | 0.694 | −0.017<br>(−0.064, +0.030) | −0.087<br>(−0.136, −0.041) |
| PAM50 (macro) | 1,017 | 0.819<br>(0.798–0.839) | 0.814 | 0.866 | +0.004<br>(−0.014, +0.023) | −0.047<br>(−0.064, −0.031) |
| TP53 | 989 | 0.832<br>(0.803–0.858) | 0.820 | 0.855 | +0.011<br>(−0.008, +0.030) | −0.023<br>(−0.039, −0.008) |
| PIK3CA | 989 | 0.631<br>(0.594–0.666) | 0.632 | 0.651 | −0.002<br>(−0.027, +0.023) | −0.020<br>(−0.044, +0.003) |
| CDH1 | 989 | 0.866<br>(0.826–0.900) | 0.852 | 0.878 | +0.015<br>(−0.012, +0.039) | −0.012<br>(−0.042, +0.018) |
| HRD high | 1,014 | 0.788<br>(0.751–0.823) | 0.753 | 0.799 | +0.035<br>(+0.006, +0.067) | −0.011<br>(−0.037, +0.016) |
| Leukocyte fraction | 1,045 | 0.746<br>(0.715–0.774) | 0.768 | 0.802 | −0.022<br>(−0.047, +0.003) | −0.056<br>(−0.078, −0.034) |
| Nodal status | 1,043 | 0.607<br>(0.570–0.640) | 0.563 | 0.574 | +0.044<br>(+0.013, +0.074) | +0.033<br>(+0.003, +0.062) |

**Extended Data Table 5.** Dependence on the encoder. Associations, replication and prediction for ER and for lobular against ductal histology, on 3-byte strings built from each encoder.

| Encoder | Task | Coverage | Associations | Unseen sites | AUROC |
|---|---|---|---|---|---|
| CONCH v1.5, every tile | ER | 0.81 | 358 | 85% | 0.861 |
|  | Lobular | 0.81 | 628 | 90% | 0.961 |
| CONCH v1.5, 400,000 tiles | ER | 0.80 | 357 | 85% | 0.865 |
|  | Lobular | 0.80 | 643 | 90% | 0.966 |
| Virchow2 | ER | 0.54 | 212 | 78% | 0.830 |
|  | Lobular | 0.54 | 206 | 80% | 0.890 |
| GigaPath | ER | 0.51 | 25 | 69% | 0.762 |
|  | Lobular | 0.51 | 40 | 74% | 0.816 |
| UNI v2 | ER | 0.37 | 23 | 55% | 0.776 |
|  | Lobular | 0.37 | 20 | 63% | 0.741 |
| CTransPath | ER | 0.61 | 38 | 74% | 0.762 |
|  | Lobular | 0.61 | 83 | 72% | 0.853 |

Every encoder’s embeddings sit on the same CONCH v1.5 tiles (the mean of the encoder’s tiles inside each), so patients, folds and labels are the same. Codebooks have 3 bytes and were fitted on 400,000 random tiles, except for the first row (the codebook of the main analysis, fitted on every tile). Coverage, share of a patient’s test tiles whose string has at least 20 carriers in the training folds. Associations, exact test of the share sum (10<sup>6</sup> draws within site) at Bonferroni 5% within the task, so the counts differ from those of the phenome-wide scan. Unseen sites, share of the associations of the three training folds that keep their direction in the held-out fold, pooled over the 5 folds. AUROC, association score of the strings, out of fold (ER 987 patients, lobular 796).

