## Supplementary Note for "Slide-wide association studies using whole-slide images and a label-free tile vocabulary"

*Corresponding author(s). E-mail(s): Hart.Steven@mayo.edu;


### Supplementary Note 1. Somatic mutations scanned on their own

The 239 genes of MC3[1] with at least 20 mutated and 20 unmutated patients give 2,423,071 tests and a threshold of $2.1 \times 10^{-8}$ (Supplementary Fig. 1). TP53 (170 associations) and CDH1 (34) pass it, and both are already among the 43 traits. The other 237 genes have none. PIK3CA ($-\log_{10} p = 7.0$) and GATA3 (7.4) come closest to the threshold, which lies at 7.7. Each of the 239 genes has at most 341 mutated patients.

In unseen sites, TP53 keeps its direction in 96% of 902 associations and CDH1 in 92% of 283. The associations of all other genes together keep it in 30 of 64 (47%), which is chance. At Bonferroni 5% within each gene, 14 genes have an association, against about 12 expected by chance. Besides TP53 and CDH1 they are GATA3, PIK3CA, MAP3K1, BRCA1 and BRCA2, and 7 genes with a single string.

The two hits survive control for mutation burden. The string $z$ of TP53 correlates with tumor mutation burden ($\rho = 0.65$), yet 155 of its 170 associations and 24 of CDH1’s 34 remain when the 45 hypermutated patients are removed.

### Supplementary Note 2. Codebooks fitted on other studies

Here the codebook is fitted only on tiles of BCNB, CPTAC-BRCA, HEROHE, CAMELYON16 and CAMELYON17, of which 64% are lymph node tiles. It codes TCGA in coarser strings, 1,403 effective strings against 6,455 for a TCGA refit, with a coverage of 0.886 (Extended Data Fig. 2a). Other encoders agree less with its grouping (GigaPath 0.437 against 0.461, Virchow2 0.546 against 0.577). Agreement is the cosine between a tile's embedding in another encoder and the mean embedding of its string's training tiles, both centered on the training mean, averaged within patient and then over patients (Methods). It is highest for a codebook fitted on HEROHE alone (GigaPath 0.450) and, as expected, lowest for codebooks fitted on lymph node alone (Extended Data Fig. 2a).

Even lymph node keeps most of the agreement. Codebooks fitted only on CAMELYON16, CAMELYON17 or both give GigaPath 0.398–0.410 and Virchow2 0.483–0.507, or 84–89% of the TCGA refit. The same strings shuffled across tiles give 0.002 and 0.001. That is about the agreement of a TCGA code with 28–63 effective strings, although these codebooks code TCGA in 660–840 (Extended Data Fig. 2b). A likely reason is that lymph node sections share the coarse tissue of primary tumors (lymphocytes, fat, fibrous tissue and, in some sections, metastatic breast carcinoma) and lack the finer distinctions within breast tissue.

The loss persists at equal coarseness. At about the same number of effective strings as a 2-byte TCGA code (1,368), the external codebook agrees less. GigaPath gives 0.437 against 0.449 and Virchow2 0.546 against 0.562, with TCGA refitted with the test fold left out (Extended Data Fig. 2b). The label signal survives (Extended Data Fig. 2c). Ten of the 11 tasks stay within the 95% interval of the TCGA-fitted AUROC (typically 0.01–0.02 lower), with 0.39–0.79 of the associations. A second TCGA seed keeps 11 of 11, with 0.87–1.10 of the associations.

### Supplementary Note 3. Tile orientation splits one pattern over several strings

Foundation-model embeddings change under the 8 symmetries of the square (4 rotations, each with and without a mirror). We measured the effect in 20,000 tiles from 200 slides. The embedding barely moves (median cosine to the identity view 0.972–0.979). Even so, each byte keeps its codeword in 63–67% of tiles, and a quarter turn changes the whole 3-byte string of 66% of tiles (Extended Data Fig. 3a). In all, 11% of tiles keep one string under all 8 views, and the 8 views of a tile fall in 4.0 strings on average (Extended Data Fig. 3b).

The cause is a small shift near cell boundaries (Extended Data Fig. 3). Variance within a tile across its views is 5.8% of the total. It is 0.6% on the first principal axis and 5–7% on axes 6–10, the finer axes that separate strings. A symmetry moves a tile about 0.55–0.6 of its distance to its codewords, enough to cross into a neighboring cell. The shift is particular to each tile. The part common to all tiles is 2–10% of it, which is the share a fixed correction could remove. The codewords that change are those near a cell boundary. A part changes under some symmetry in 95% of tiles in the decile closest to a boundary, against 9–14% in the farthest (Extended Data Fig. 3c).

Rare strings are the least stable. In the rarest quarter of strings, 0.5% of tiles keep one string under all views, against 29.5% in the commonest (Extended Data Fig. 3d).

Stability predicts portability (Extended Data Fig. 3e, with the phenome-wide associations of the 11 pairs pooled). The share of associations that are testable rises from 22% in the least stable quarter of strings to 51% in the most stable. Of the testable associations, the share that keep their direction at one-sided $p < 0.05$ rises from 30% to 56%.

Averaging an embedding over all 8 views makes its string invariant by construction. Averaging over the 4 rotations alone leaves a dependence on the mirror image, since 65% of tiles and their mirror images get the same string. The averaged string matches the identity string for about half the tiles (49%), so averaged strings are a new vocabulary to be tested again (Extended Data Fig. 3f).

We therefore built averaged strings on all 4,074,948 TCGA tiles, with 8 views each and new 2-, 3- and 4-byte codebooks. Coverage and agreement move little. At 3 bytes, coverage is 0.814 against 0.809 for the current strings, and agreement is 0.005 higher for GigaPath and for Virchow2 (above twice the seed noise). At 4 bytes, coverage is 0.613, below the 0.80 floor, so the finest admissible code stays at 3 bytes. Refitted on the training folds, the 3-byte averaged code covers 0.808 against 0.802. Averaging over 4 rotations gives agreement within 0.001 of the 8-view mean and slightly lower coverage (0.809).

Orientation still splits strings after averaging. Under the averaged codebook, 13% of tiles keep one string across all 8 views (11% before), and a tile has 3.9 distinct strings among its views (4.0 before). The stored single-view string equals the averaged string for 49% of tiles. The averaged embeddings keep 97% of the variance. On the 11 tasks, averaged strings give 1 gain, 0 losses and 10 unchanged, against the interval of the current strings. The gain is on HER2, which has 2–3 associations, and a second seed moves that task by $+0.032$ against $+0.092$ for the averaged strings. The median AUROC change is $-0.0003$, against $-0.0012$ for a second seed. SlideWAS therefore performs the same after accounting for the symmetries, and the current strings are kept (Extended Data Fig. 3).

### Supplementary Note 4. k-means clusters in place of strings

We asked whether plain k-means clusters of the whole embedding, tested the same way, give the results of the 3-byte strings. We fitted k-means on all 4,074,948 CONCH v1.5 embeddings with 16,384 and 65,536 centers, which bracket the 13,286 strings with at least 20 carriers. It ran for 25 iterations, as the product quantizer did, from centers drawn at random among the tiles. The algorithm is that of FAISS k-means[2], run on one GPU in PyTorch. Each tile takes the label of its nearest center. The labels then enter the same scan, threshold, replication in unseen sites, prediction and agreement as the strings, computed by the same code. Applied to the strings, that code reproduced all 2,596 associations.

With 16,384 centers, k-means came close to the strings. It found 2,533 phenome-wide associations in 20 traits, against 2,596 in 23. In unseen sites, 94.5% of the associations of binary traits kept their direction, against 96.1%. The median change in out-of-fold accuracy over the 43 traits was $+0.004$. Among the 11 prediction tasks, only HER2 changed by more than chance (+0.053, paired 95% interval 0.004–0.103). Other encoders agreed slightly more with the clusters (GigaPath 0.495 against 0.471, Virchow2 0.601 against 0.584), as expected from a method that fits the whole embedding. The clusters are close to equal in size, so fewer tiles fall in a cluster with 20 carriers (coverage 0.66 against 0.81).

Finer k-means lost power. With 65,536 centers, coverage fell to 0.27, and the 35,593 clusters with 20 carriers made the threshold stricter. The scan found 954 associations, and accuracy fell on 18 of the 43 traits. The product code balances these demands. Its strings vary in size with the tissue they hold, so common tissue falls in a few large strings and rare tissue in many small ones (6,412 effective strings among 113,650). A quarter turn kept the label of 47% of tiles with 16,384 centers and 44% with 65,536, against 34% for the strings.

The main difference is the cost of coding. On one CPU core, the product quantizer coded a tile in 24 microseconds, against 1,140 for 16,384 centers and 5,160 for 65,536. For the 90 billion tiles of 25 million slides, this comes to about 590 CPU-hours against 29,000 and 129,000. On a GPU, fitting took 3.3 and 16 minutes and coding all TCGA tiles 11 and 47 seconds, so k-means is feasible at the scale of this study. The gap widens with resolution. A 4-byte product code tells apart 4.3 billion patterns at the cost per tile of 4 groups of 256 centers, and the code can be lengthened as a cohort grows (Extended Data Fig. 1). A k-means vocabulary of that resolution would need a center for every pattern.

### Supplementary Note 5. Clusters and tests as in histomorphological phenotype learning

We built a vocabulary as histomorphological phenotype learning (HPL) does[3] and tested it in two ways. HPL learns its own tile embeddings. We kept the CONCH v1.5 embeddings, so that only the vocabulary and the test differ from SlideWAS. We drew 200,000 of the 4,074,948 TCGA tiles at random and linked each to its 250 nearest neighbors, which gave a graph of 40.7 million edges. Leiden clustering[4] ran at 10 resolutions from 0.05 to 3.0, and the number of clusters rose from 2 to 30. HPL kept 46 clusters in its lung cohort. We kept the 30 clusters of the highest resolution, the closest to that number. Each other tile took the commonest cluster among its 250 nearest sampled tiles. This rule gave back the Leiden cluster of 91% of the sampled tiles.

The HPL test follows the paper. A patient's composition is the share of its tiles in each cluster, with zeros replaced by $1/C^2$ for $C$ clusters, then put on the centered log-ratio scale. Each cluster is correlated with the trait by Spearman's rank correlation over all tested patients, with the sites pooled, and the Benjamini–Hochberg procedure holds the false discovery rate at 5%[5]. We applied it to the 39 traits that are not survival end points. The raw shares of the same clusters also entered the SlideWAS scan, with the threshold, replication in unseen sites and prediction of Supplementary Note 4.

The two tests treat site differently. The HPL test found 478 associations in 38 of the 39 traits. They include 17 clusters for the year of diagnosis, 17 for prospective collection and 1 for the negative control, three traits the strings left without association. We ran 20 null scans per trait to see why. With the trait shuffled over all patients, the HPL test found a false association in 4.3% of binary scans, as did SlideWAS on the same clusters. With the trait shuffled within site, which keeps each site's share of cases, the HPL test found one in 30% of binary and 68% of continuous scans, against 4.0% and 1.3% for SlideWAS. A pooled correlation thus reads a difference between sites as a difference in tissue.

Thirty clusters also cost resolution. SlideWAS on the clusters found 129 associations in 23 traits, as many traits as the strings reached with 2,596 associations. Of the 30 clusters, 22 were associated with at least one trait. In unseen sites, 95.4% of these associations kept their direction and 68.9% reached one-sided $p < 0.05$, against 96.1% and 71.1% for the strings. For the HPL test, with associations found by Benjamini–Hochberg on 3 folds, the shares were 85.6% and 52.9%. Every tile falls in a cluster, so coverage is 1, against 0.81 for the strings. Out-of-fold accuracy fell on 20 of the 43 traits and rose on 2 (margin +/close and Black vs White), with a median change of $-0.018$. A few dozen clusters give a short list of phenotypes that a reader can review one by one. A scan of many traits across sites gains from the finer strings and the test within site.

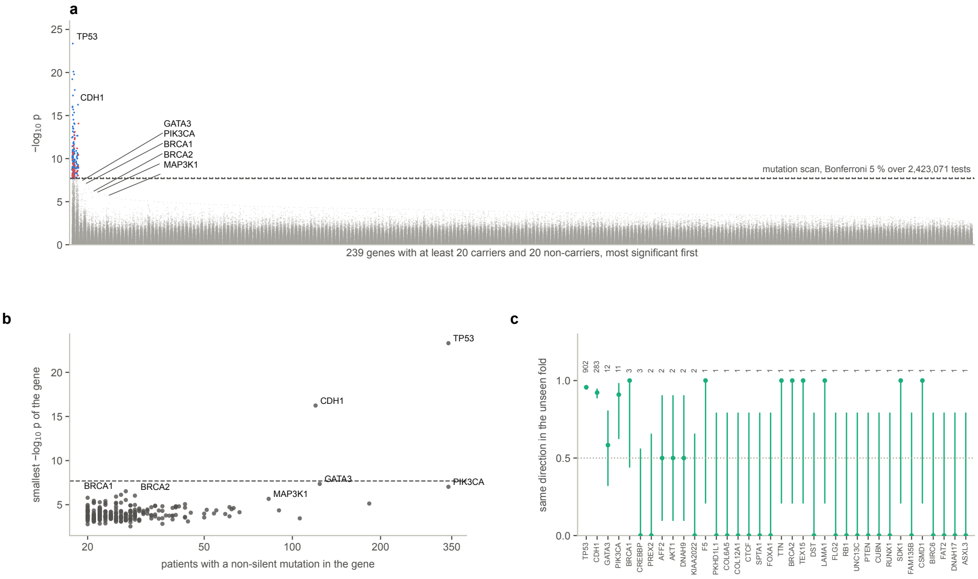


**Supplementary Fig. 1 Somatic mutations scanned on their own reach the threshold for TP53 and CDH1.** **a**, Every 3-byte string in each of 239 genes (MC3 non-silent mutations in the primary tumor) with at least 20 mutated and 20 unmutated patients, genes ordered from the most significant to the least. Dashed line, Bonferroni 5% over the 2,423,071 tests of these genes ($2.1 \times 10^{-8}$). Dotted line, the same over these and the 43 traits of Fig. 3 ($1.7 \times 10^{-8}$). Blue, enriched in mutated patients. Red, depleted. Share sum, saddlepoint p. **b**, The smallest $-\log_{10} p$ of each gene against its number of mutated patients. **c**, Replication of the associations found on 3 training folds, in the unseen fold, pooled over the 5 folds, for the genes with at least 1 association. Dots, share of associations that keep their direction, with 95% intervals. Numbers, associations checked. Dotted line, chance.

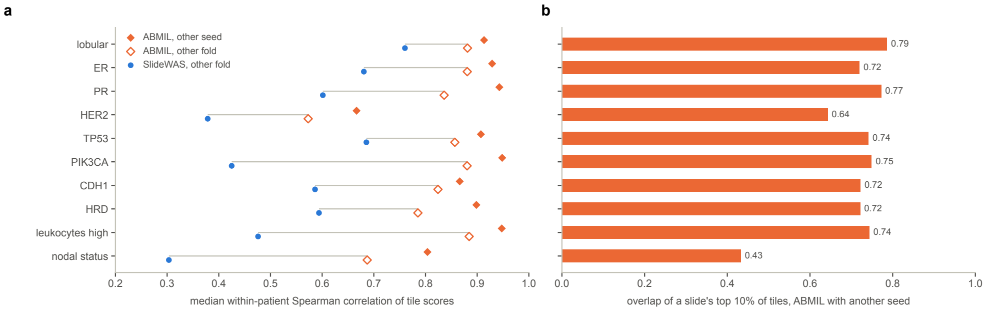


**Supplementary Fig. 2 Tile rankings move between training runs, for ABMIL and for SlideWAS.** **a**, Median over patients of the within-patient Spearman correlation of tile scores, for 10 tasks. Shown are ABMIL attention with another seed (same patients), ABMIL attention from another fold (other patients) and SlideWAS tile scores from another fold. The correlation across folds is 0.30–0.76 for SlideWAS and 0.57–0.88 for ABMIL attention. **b**, ABMIL with another seed. Overlap of each slide's top 10% of tiles, median over patients. Retraining moves about a quarter of a slide's top 10% of tiles on a typical task.
